# The degree of Amyloid β pathology determines the impact of autophagy deficiency

**DOI:** 10.64898/2026.11.26.769213

**Authors:** Richeng Jiang, Lovisa Johansson, Simone Tambaro, Arturo G Isla, Valerie Sackmann, Delia-Denisa Dunca, Yuxi Guo, Tomas Roos, Hazal Haytural, Anna Widgren, Makoto Shimozawa, Fengna Chu, Luis E Arroyo-García, Hugo Balleza-Tapia, Misaki Sekiguchi, Yukio Matsuba, Takashi Saito, Takaomi Saido, Jonas Bergquist, André Fisahn, Gunnar Gouras, Martin Hallbeck, Per Nilsson

**Affiliations:** Department of Neurobiology, Care Sciences and Society, Center for Alzheimer Research, Division of Neurogeriatrics, Karolinska Institutet, Stockholm, Sweden; Department of Otolaryngology Head and Neck Surgery, The First Hospital of Jilin University, Changchun, China; Department of Biomedical and Clinical Sciences, Linköping University, Linköping, Sweden; Experimental Dementia Research Unit, Department of Experimental Medical Science, Lund University, Lund, Sweden; Department of Chemistry – BMC, Analytical Chemistry and Neurochemistry, Uppsala University, Uppsala, Sweden; Laboratory for Proteolytic Neuroscience, RIKEN Center for Brain Research, Wako, Japan; Department of Clinical Pathology, Linköping University Hospital, Region Östergötland, Linköping, Sweden

**Keywords:** Alzheimer’s disease, Aβ metabolism, animal behavior, *App* knock-in, autophagy, electrophysiology, exosomes, mass spectrometry, neurodegeneration

## Abstract

Alzheimer’s disease (AD) is characterized by amyloid β (Aβ) deposition, tau aggregation and impaired proteostasis, including autophagy dysfunction. However, how autophagy deficiency affects Aβ pathology and disease progression remains unclear. We crossed excitatory neuron-specific Atg7 knockout mice with App knock-in mice (App^NL-F/NL-F^ and App^NL-G-F/NL-G-F^) and assessed Aβ pathology, extracellular vesicle (EV) release, cognition, gamma oscillatory activity, cell death, brain atrophy and proteomic changes. Autophagy deficiency reduced extracellular Aβ plaque burden despite increased release of Aβ-containing EVs. Notably, combined Arctic-Aβ pathology and autophagy deficiency impaired gamma oscillatory activity, behaviour and memory, activated cell death signalling and shortened lifespan. CA1 proteomics identified a voltage-gated potassium channel subunit markedly increased upon Atg7 deletion. Surprisingly, less pronounced Aβ pathology counteracted several detrimental effects, potentially through improved cellular transport and reduced protein translation. These findings reveal that autophagy regulates Aβ metabolism and that Aβ pathology severity determines the consequences of autophagy deficiency, highlighting autophagy modulation as a context-dependent therapeutic target in AD.

## Introduction

Alzheimer’s disease (AD) is the most common form of dementia, characterized by memory loss and cognitive decline. A hallmark of AD is the accumulation of amyloid β-peptide (Aβ), which leads to intracellular Aβ aggregates and the formation of extracellular plaques [1, 2]. The majority of AD patients are sporadic which lack a strong genetic link, indicating that additional cellular mechanisms contribute to the pathology. Autophagosomes accumulate in dystrophic neurites in both human AD brains and mouse models, indicating impaired macroautophagy [3–5]. Macroautophagy (herein referred to as autophagy), a key process in maintaining cellular proteostasis, involves the sequestration and delivery of toxic protein aggregates and damaged organelles to lysosomes for degradation [6, 7]. In AD, autophagy-inhibitory mTOR signaling and lysosomal hydrolase levels are increased [8], reflecting impaired autophagosomal-lysosomal clearance [9]. Interestingly, Aβ directly affects autophagy; endocytosis of exogenous Aβ inhibits autophagy by increasing mTOR signaling [10]. Furthermore, Familial AD-associated mutations in Presenilin-1 (PS1) disrupt lysosomal proteolysis [8, 11], contributing to decreased degradation of Aβ. Autophagy also supports axonal homeostasis [12] and its deficiency leads to neurodegeneration [10, 12–17]. Notably, autophagy influences Aβ metabolism; autophagosomes generate and contain Aβ [18] and oxidative stress-induced autophagy increases Aβ production [19] whereas activation of autophagy by rapamycin reduces intracellular Aβ levels and improves cognition in AD models [10]. Long-term rapamycin treatment reduces plaque load [20], and has also been applied in clinical trials of AD patients [21, 22]. On the other hand, heterozygous deletion of autophagy initiating Beclin1, which is decreased in early AD, increases both intracellular and extracellular Aβ load [23]. We previously demonstrated that excitatory neuron-specific autophagy-deficiency through genetic deletion of autophagy-related gene 7 (Atg7) reduces Aβ plaque load caused by reduced Aβ secretion in APP transgenic mice [24–27]. One secretory pathway that Aβ utilizes is via exosomes, small extracellular vesicles (EVs), which are formed in multivesicular bodies (MVBs) and that can either fuse with autophagosomes or be released to extracellular space. Hence, exosomes are crucial for intercellular communication and cellular disposal [25, 26] and increased levels of exosomal Aβ in AD brains [26] have been found and may thus correlate with impaired autophagy.

In this study, we crossed excitatory neuron-specific autophagy-deficient mice with two different *App* knock-in models that are free of potential artefacts caused by amyloid precursor protein (APP) overexpression in APP transgenic mice: *App^NL-F/NL-F^* mice with the Swedish (KM670/671NL) and Beyreuther/Iberian (I716F) mutations, and *App^NL-G-F/NL-G-F^* mice with the additional Arctic (E693G) mutation [28]. These models produce high levels of Aβ42 and Arctic-Aβ42 respectively, while maintaining physiological APP levels. *App^NL-F/NL-F^* mice develop plaques from 6 months-of-age whereas the *App^NL-G-F/NL-G-F^* mice develop plaques from 2 months-of-age leading to severe Aβ pathology, neuroinflammation and synaptic alterations. In agreement with previously obtained data from autophagy-deficient APP transgenic mice, we found that deletion of autophagy markedly reduced extracellular Aβ plaques. Strikingly, differential effects on intracellular Aβ levels, cell death, and downstream behavior were seen between the two different mouse models. In *App^NL-G-F/NL-G-F^* mice, severe Aβ pathology exacerbated the autistic-like behavior and memory impairment seen in autophagy deficient mice, while the milder Aβ pathology in the *App^NL-F/NL-F^* mice ameliorated the autistic-like behavior. Hence, level of Aβ accumulation, or Aβ alloform, impacts the phenotype of autophagy deficient mice.

## Results

### Neuronal autophagy deficiency in *App* knock-in mice shortens life span and reduces extracellular and intracellular Aβ deposition

We previously demonstrated that deletion of autophagy in excitatory neurons, via conditional knock-out (cKO) of autophagy-related gene 7 (Atg7) in APP23 mice [27], drastically affects Aβ metabolism, including reducing Aβ plaque deposition. This was achieved by crossing *Atg7^flox/flox^* mice [12] with Calcium/calmodulin-dependent protein kinase II (CaMKII)-*Cre* Tg mice [29]. To circumvent potential artefacts of APP overexpression in APP23 mice, we here investigated autophagy’s role in a model free of APP overexpression. We generated excitatory neuron-specific autophagy-deficient *App* knock-in mice, *Atg7^flox/flox^*; CaMKII*-Cre* x *App^NL-F/NL-F^* (hereafter called *Atg7 cKO x App^NL-F/NL-F^*) and *Atg7^flox/flox^*; CaMKII*-Cre* x *App^NL-G-F/NL-G-F^* (hereafter called *Atg7 cKO x App^NL-G-F/NL-G-F^*) mice, to explore the effect of two different severities and alloforms of Aβ (Aβ42 and Arctic Aβ42). Autophagy-deficiency in these mice led to shorter life span, particularly pronounced in the *Atg7 cKO x App^NL-F/NL-F^* and *Atg7 cKO x App^NL-G-F/NL-G-F^* mice, with only 36% and 25% respectively surviving until 24 months of age reduced body weight compared to the WT control mice, as similarly observed in our previous report with *Atg7 cKO x APP23* mice [27], (**Figure 1a,b**). The body weight in *Atg7 cKO x App^NL-F/NL-F^* mice was significantly higher than in *Atg7 cKO* and *Atg7 cKO x App^NL-G-F/NL-G-F^* mice (**Figure 1b**). Significantly less extracellular Aβ deposits were found in 16- and 24-months-old *Atg7 cKO x App^NL-F/NL-F^* mice in both cortex and hippocampus, compared to the same areas of age matched *App^NL-F/NL-F^* mice (**Figure 1c,d and Supp Fig S1a,b**), similar to the effects previously observed in autophagy-deficient APP23 mice [27]. No difference in extracellular Aβ deposits were observed in cortex and hippocampus of autophagy-competent 16-months-old *Atg7^flox/wt^* x *App^NL-F/NL-F^* and *Atg7^flox/wt^*; CaMKII*-Cre* x *App^NL-F/NL-F^* mice, confirming that the changes of Aβ metabolism are indeed caused by autophagy deficiency and not by the expression of CaMKII*-Cre* recombinase itself (**Supp Figure S1c,d**). Consistent with the reduced Aβ depositions in *Atg7 cKO x App^NL-F/NL-F^* mice, similar reductions of Aβ plaques were observed in *Atg7 cKO x App^NL-G-F/NL-G-F^* and *Atg7 cKO x App^NL-G-F/wt^* mice as compared to *App^NL-G-F/NL-G-F^* and *App^NL-G-F/wt^* mice respectively at 18 months of age (**Figure 1c,d and Figure S1e,f**). Interestingly and oppositely to the effects observed in autophagy-deficient APP23 mice, genetic deletion of Atg7 also decreased intracellular Aβ (iAβ) in *Atg7 cKO x App^NL-F/NL-F^* mice especially in CA1 region of hippocampus (**Fig 1 e-h**) but not in *Atg7 cKO x App^NL-G-F/NL-G-F^* mice (**Figure S2a**). These findings suggests that excitatory neuron-specific autophagy-deficiency affects Aβ metabolism and leads to reduced extracellular Aβ deposits in both *App^NL-F/NL-F^* and *App^NL-G-F/NL-G-F^* mice.

**Figure 1.**
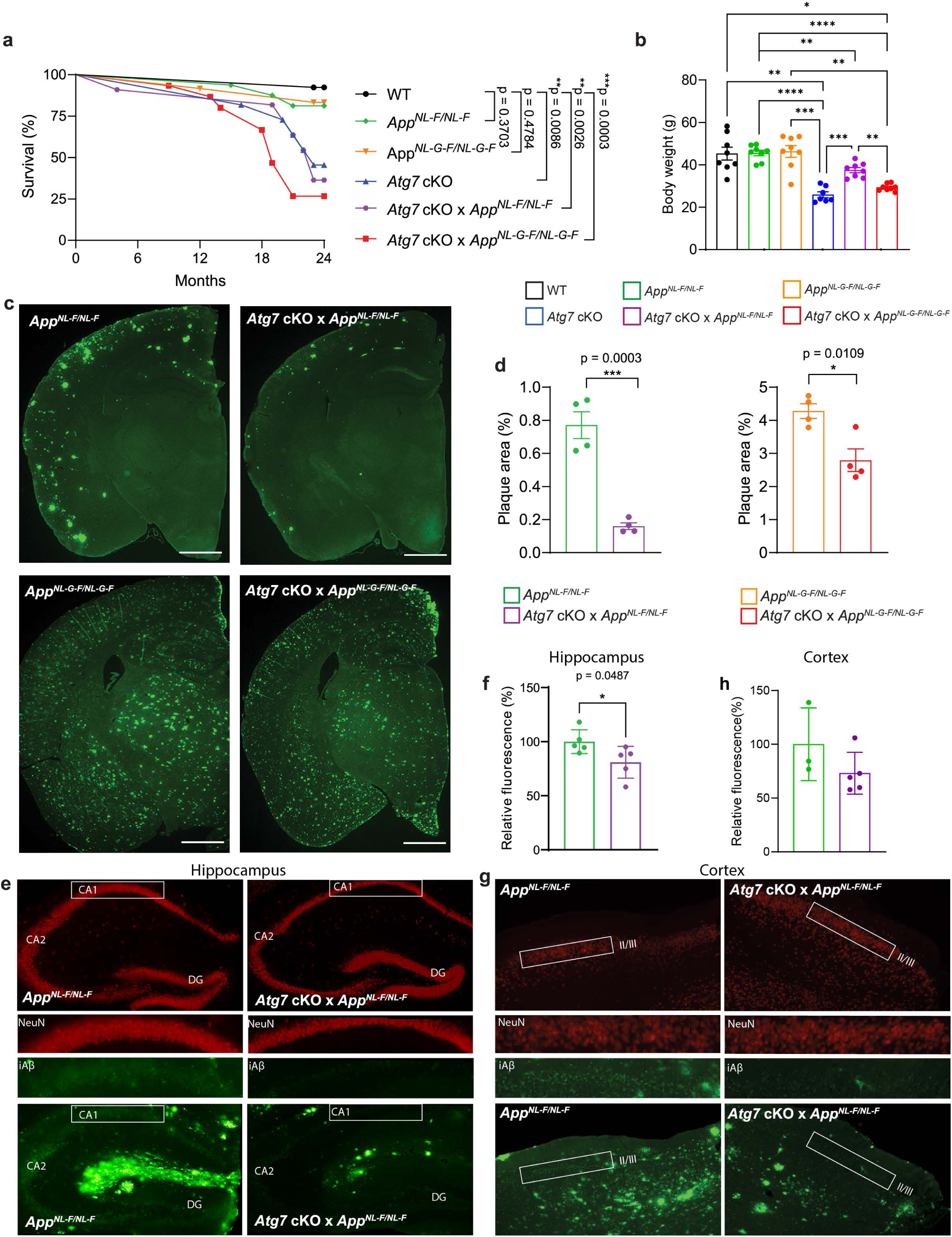
Autophagy-deficiency in App knock-in mice reduces extracellular Aβ depositions. (**A**) Kaplan-Meier survival curves of WT (n = 13), App^NL-F/NL-F^ (n = 16), App^NL-G-F/NL-G-F^ (n = 12), Atg7 cKO (n = 11), Atg7 cKO x App^NL-F/NL-F^ (n = 11), Atg7 cKO x App^NL-G-F/NL-G-F^ (n = 15) mice. (**p < 0.01, ***p < 0.001). (**B**) Mouse body weight measurement at 18 months old WT, App^NL-F/NL-F^, App^NL-G-F/NL-G-F^, Atg7 cKO, Atg7 cKO x App^NL-F/NL-F^, Atg7 cKO x App^NL-G-F/NL-G-F^ mice. (n = 8, *p < 0.05, **p < 0.01, ***p < 0.001, ****p < 0.0001). (**C**) Immunohistochemistry of extracellular Aβ plaques in the brains of 16-months-old Atg7 cKO x App^NL-F/NL-F^ and App^NL-F/NL-F^ mice, and 18-months-old Atg7 cKO x App^NL-G-F/NL-G-F^ and App^NL-G-F/NL-G-F^ mice. Scale bars, 1000 µm. (**D**) Quantification of the percentage of plaque areas in the whole brain at Bregma -1.46mm. (n = 4, *p < 0.05, ***p < 0.001). (**E**) staining of intracellular Aβ (iAβ) in hippocampus and quantified in (**F**). (**G**) staining of iAβ in cortex and quantified in (**H**). Data in (a) were quantified by Log-rank (Mantel-Cox) test; Data in (b) were analyzed by Brown-Forsythe ANOVA test followed by Dunnett’s T3 multiple comparisons test after Grubbs (Alpha = 0.05) outlier identification; Data in (d) and (f) were analyzed by two-tailed student’s t-test. Data are represented as mean ± SEM. ns: not significant.

### Genetic inhibition of autophagy accelerates the release of small EVs

To investigate the correlation between intracellular trafficking, secretion, and the reduced Aβ plaque load, we decided to focus on the *App^NL-F/NL-F^* mouse model exhibiting decreased intracellular Aβ. To explore the autophagy-mediated secretory pathway of Aβ and the possible involvement of small EVs in the secretion of Aβ, we purified small EVs from cortex and hippocampus of 16-month-old wildtype (WT), *App^NL-F/NL-F^*, *Atg7* cKO, and *Atg7 cKO x App^NL-F/NL-F^* mice, as previously described [30]. Nanoparticle tracking analysis (NTA) showed mode size typical for small EVs (<150 nm) from both cortex and hippocampus (**Figure 2a,b,d,e**). Interestingly, cortical EVs from *App^NL-F/NL-F^*, *Atg7* cKO, and *Atg7 cKO x App^NL-F/NL-F^* mice were significantly smaller than those from WT mice which had a mode size of 128.5 nm i.e. the size corresponding to the most abundant EVs, (**Figure 2a,b**), although the mean size (**Figure S2b**) and EV concentrations (**Figure 2c**) were not different among these four mouse groups. No differences were found in the size or concentrations of the EVs from the hippocampus of these four mouse groups (**Figure 2d,e, Figure S2c, Figure 2f**). Immunoblotting confirmed the extracellular vesicle-origin by presence of EV markers CD63 and flotillin-1, and the absence of cellular marker calnexin and synaptic vesicle marker synaptophysin 1 (**Figure 2g**). Notably, key autophagy proteins p62 and LC3-II were both detected in small EVs, suggesting a direct link between autophagy and EV biogenesis, potentially due to the fusion of multivesicular bodies (MVBs) and autophagosomes to form amphisomes (**Figure 2g,h**) and the link was further confirmed by altered post translational modifications of p62 incorporated in EVs upon autophagy deletion (**Figure 2h**).

**Figure 2.**
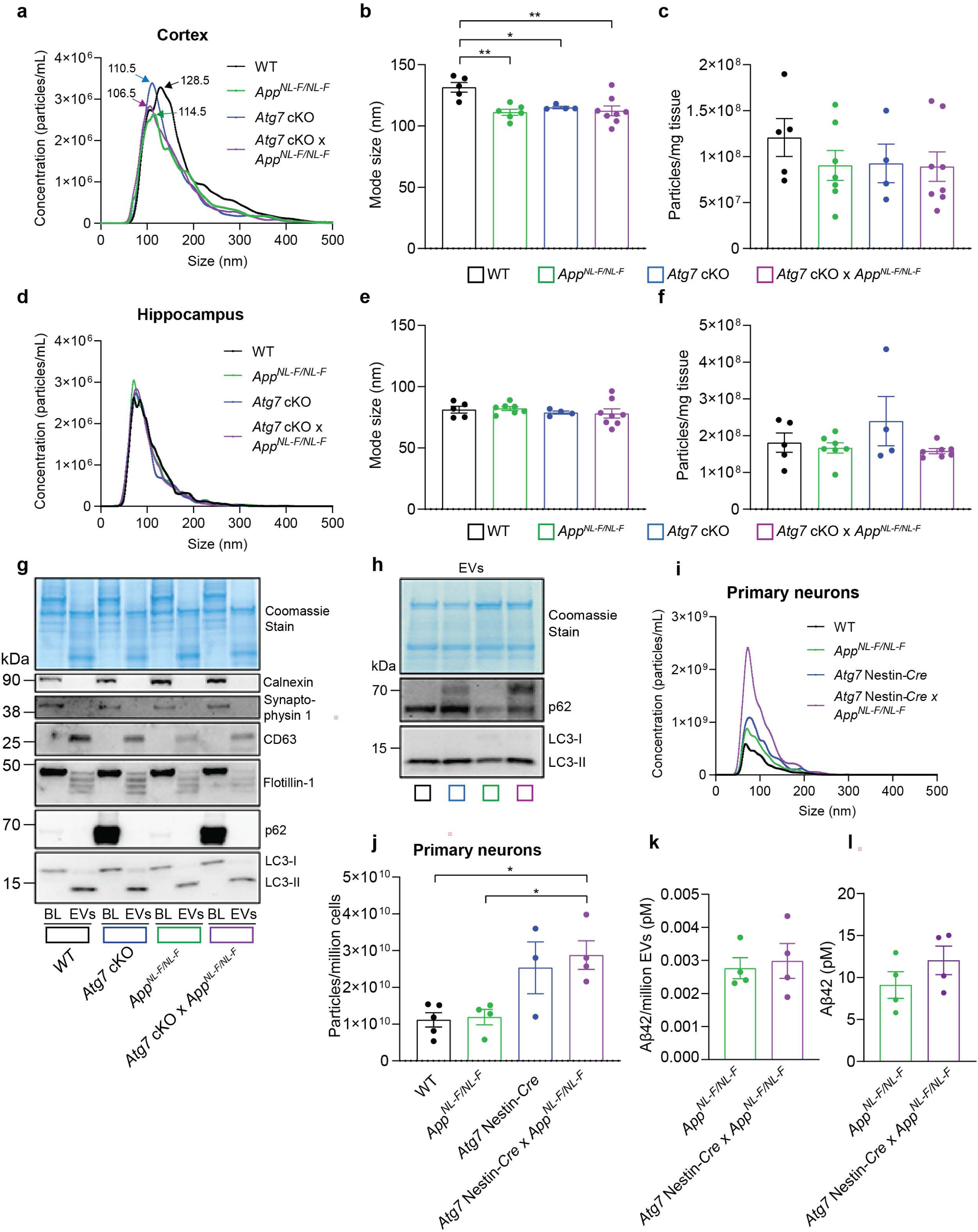
Lack of autophagy accelerates neuron derived EV release. Brain derived EVs from cortex (**A-C**) and hippocampus (**D-F**) were isolated from 16 months old WT (n = 5), App^NL-F/NL-F^ (n = 7), Atg7 cKO (n = 4), and Atg7 cKO x App^NL-F/NL-F^ (n = 8) mice. (**A**) Size distribution of cortex derived EVs by NTA, and quantification of (**B**) the mode size and (**C**) EV concentrations. (*p < 0.05, **p < 0.01). (**D**) Size distribution of hippocampus derived EVs by NTA, and quantification of (**E**) the mode size and (**F**) EV concentrations. Immunoblots (**G**) showing presence of EV markers CD63 and flotillin-1, while showing the absence of calnexin and synaptophysin 1, demonstrating no cellular or synapse vesicle contamination in the EV isolation. In addition, the immunoblotting of autophagy markers p62 and LC3 shows EVs contains LC3-II. Equal loading of the samples was confirmed with Coomassie staining of the gel. Immunoblots (**H**) of EVs showing autophagy markers p62 and LC3. Equal loading of samples was confirmed with Coomassie staining of the gel. (**I-J**) Primary neuron derived EVs were isolated from cortex and hippocampus of E16-17 embryonic brains of WT (n = 5), App^NL-F/NL-F^ (n = 4), Atg7^flox/flox^; Nestin-Cre (n = 3), Atg7^flox/flox^; Nestin-Cre x App^NL-F/NL-F^ (n = 4) mice. The EV concentrations (*p < 0.05) and (**K**) Aβ42 concentration per million EVs were quantified. (**L**) demonstrates Aβ42 concentration in total EV sample. The outliers were identified by Grubbs (Alpha = 0.05); Data in (b,e,h) were analyzed by one-way ANOVA followed by Tukey’s multiple comparisons test; Data in (c,f) were analyzed by Kruskal-Wallis test followed by Dunn’s multiple comparisons test; Data in (i) were analyzed by two-tailed student’s t-test. Data are represented as mean ± SEM. BL: Brain Lysate; EVs: extracellular vesicles. Original blots shown in Supplementary files 2.

Brain tissue isolations contain a heterogenous mix of EVs from different cellular origins. Therefore, to specifically investigate neuronal EVs we measured EVs from primary neuronal culture media. We prepared neuronal primary cultures from hippocampus and cortex of *Atg7^flox/flox^*; Nestin*-Cre* mice crossed with *App^NL-F/NL-F^* mice. Since the Nestin-*Cre* transgenic mice exhibit target gene deletion already in embryonic development [31], the primary neurons from the *Atg7^flox/flox^*; Nestin*-Cre* embryos exhibit autophagy-deficiency by genetic deletion of *Atg7* whereas Nes-Cre negative littermates served as controls. Small EVs were purified from conditioned media and were found to contain known EV markers and had a typical size for small EVs (**Figure S2d-f, Figure 2i**). Interestingly, the amount of small EVs released from *Atg7^flox/flox^*; Nestin*-Cre* x *App^NL-F/NL-F^* primary neurons was significantly higher compared to controls (**Figure 2i,j**), indicating that autophagy deficiency enhances EV release to compensate for inhibited autophagy-associated degradation. Relative Aβ42 levels per million EVs were similar in the EVs derived from both autophagy-deficient and autophagy-competent neurons (**Figure 2k**) whereas a non-significant trend towards a higher level of total Aβ42 was observed in the total EV content from Atg7-deleted neurons (**Figure 2l**). These results suggest that autophagy deficiency in neurons increases the Aβ42 secretion via enhanced EV release, rather than through increased Aβ42 loading per EV. Thus, the decreased intracellular Aβ levels in the neurons of autophagy-deficient *App* mice, could be linked to the increase in EV release. However, the decreased Aβ plaque deposition in the autophagy-deficient *App* mice is most likely mediated through other pathways, including a reduction of other secretory pathways of Aβ or increased uptake of Aβ-containing EVs by other cells such as microglia.

### Loss of neuronal autophagy increases cellular transport but decreases ribosomal translation

To identify cellular pathways that could underlie the altered EV release and Aβ trafficking, we performed laser microdissection of CA1 pyramidal cells, which are morphologically easy to identify, followed by label-free mass spectrometry, identifying 2753 proteins (**Figure 3a**). 742 proteins were identified in all the individuals from WT, *App^NL-F/NL-F^*, *Atg7* cKO and *Atg7 cKO x App^NL-F/NL-F^* mice (**Figure 3b**) while a total of 106 proteins were significantly (FDR<0.05) altered in pairwise comparisons. Notably, 11 proteins were specifically found in autophagy-deficient mice and one of which was sequestosome-1/p62 confirming successful isolation of CA1 pyramidal cells (**Figure 3b**) where immunostaining show that sequestosome-1/p62 is highly abundant in CA1 pyramidal cell layer of hippocampus in autophagy-deficient mice whereas no sequestosome-1/p62-positive signals were detected in WT and *App^NL-F/NL-F^* mice (**Figure 3c**). In addition, APP levels were unaltered among the four groups, confirming previous data [27]. Principal component analysis (PCA) of significantly altered proteins showed distinct clustering of autophagy-deficient mice, separated from the clustering of autophagy-competent mice (**Figure 3d**) showing that autophagy-deficiency has a stronger effect on the proteome than Aβ amyloidosis. Gene ontology (GO) analysis interestingly revealed that the identified upregulated proteins induced by autophagy-deficiency were associated with the biological process “transport” such as clathrin-dependent endocytosis, protein transport, and regulation of transport, while downregulated proteins were associated with the “translation” biological process including cytoplasmic translation, translational elongation, regulation of translation, RNA processing, and ribosomal subunit assembly (**Figure 3e, f**). Notably, reticulon proteins involved in negative regulation of Aβ generation and ApoE, strongly implicated in AD, were significantly increased in autophagy-deficient mice **(Figure 3f-j)**. The voltage-gated potassium channel subunit β-2 (KCNAB2), which has been shown to upregulate apoptosis [32], was also remarkably upregulated in autophagy deficient mice (**Figure 3j**). Additionally, the protein kinase A (PKA) subunits cAMP-dependent protein kinase type I-alpha regulatory subunit (PRKAR1A) and cAMP-dependent protein kinase catalytic subunit α (PRKACA) – proteins connected to e.g. long term potentiation (LTP), memory, and anxiety-related behavior [33] – were also significantly upregulated in autophagy deficient mice (**Figure 3k-i**). Autophagy-deficiency led to only one protein to be downregulated more than 50%, wolframin which has been implicated in wolfram syndrome characterized by ER stress, cell death and neurodegeneration [34].

**Figure 3.**
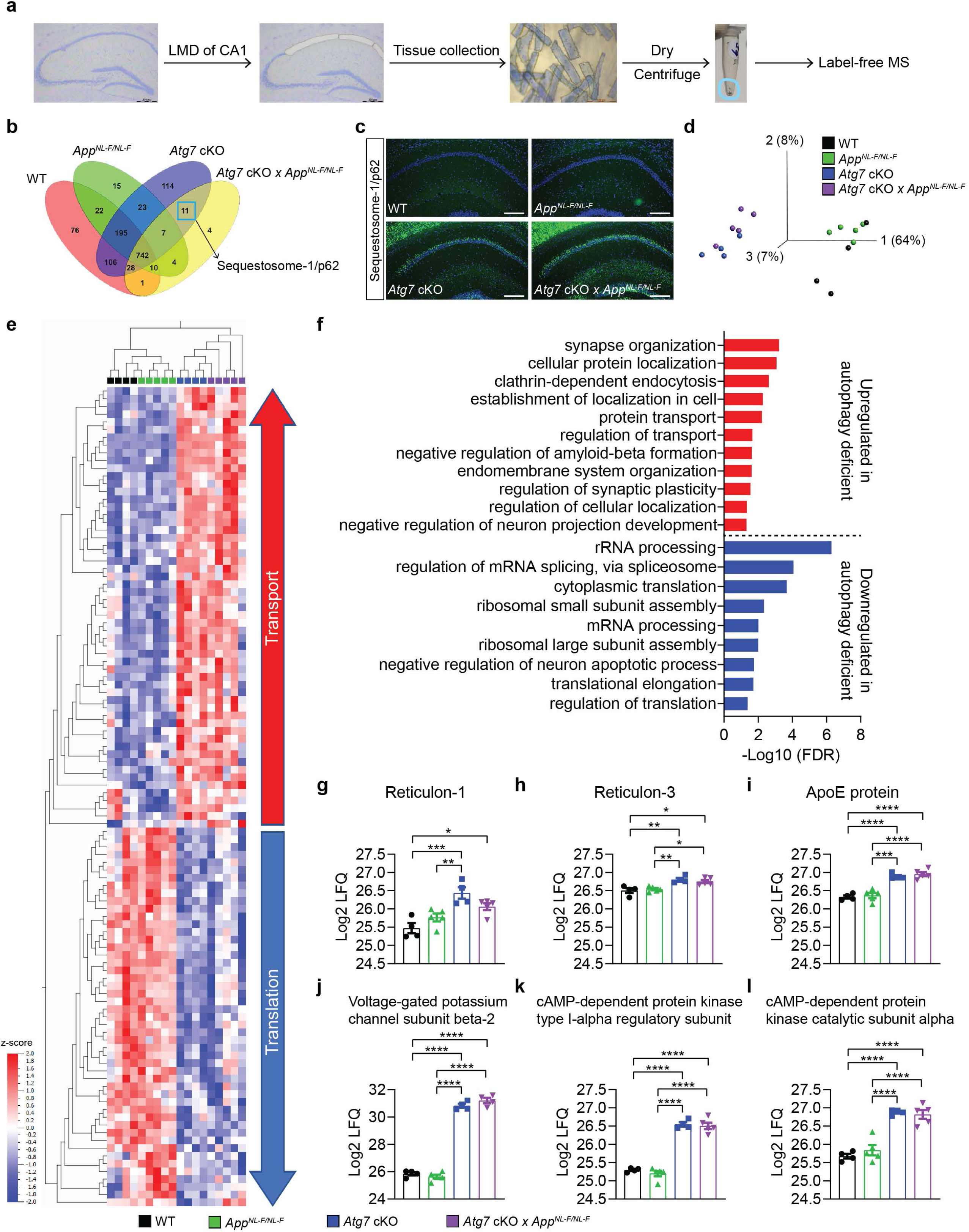
Autophagy-deficiency increases cellular transport but decreases ribosomal translation revealed by MS and pathway analysis. (**A**) Scheme of LMD sample preparation. (**B**) Number of proteins identified by label-free MS of CA1 pyramidal cell layer in 19 months old WT (n = 4), App^NL-F/NL-F^ (n = 5), Atg7 cKO (n = 4), Atg7 cKO x App^NL-F/NL-F^ (n = 5) mice. (**C**) Immunostaining of p62 in hippocampus of 18 months old WT, App^NL-F/NL-F^, Atg7 cKO and Atg7 cKO x App^NL-F/NL-F^ mice. (**D**) PCA of significantly (FDR < 0.05) altered proteins identified by label-free MS in all the WT, App^NL-F/NL-F^, Atg7 cKO and Atg7 cKO x App^NL-F/NL-F^ mice. (**E**) Heatmap of significantly (Z-score, FDR < 0.05) altered proteins. (**F**) Significantly upregulated or downregulated proteins were uploaded to GO and the most specific subclasses of biological processes were listed and sorted by FDR value. FDR of biological processes less than 0.05 were selected. (**G**) LFQ alterations of reticulon-1, (**H**) reticulon-3, (**I**) ApoE protein, (**J**) voltage-gated potassium channel subunit beta-2, (**K**) cAMP-dependent protein kinase type I-alpha regulatory subunit, (**L**) cAMP-dependent protein kinase catalytic subunit alpha in WT, App^NL-F/NL-F^, Atg7 cKO and Atg7 cKO x App^NL-F/NL-F^ mice. (n = 4-5, *p < 0.05, **p < 0.01, ***p < 0.001, ****p < 0.0001). Scale bars, 200 µm (c). Data in (g-l) were analyzed by One-way ANOVA test followed by Tukey’s multiple comparisons test. Data are represented as mean ± SEM. LMD: laser microdissection; MS: mass spectrometry; GO: gene ontology; LFQ: label-free quantification.

We further explored the protein alterations driven by Aβ amyloidosis in autophagy-competent and autophagy-deficient background; two-group comparisons (WT vs *App^NL-F/NL-F^* and Atg7 cKO vs Atg7 cKO x *App^NL-F/NL-F^*) indicated that Aβ amyloidosis upregulates ribosomal proteins in both *App^NL-F/NL-F^* and *Atg7 cKO x App^NL-F/NL-F^* mice (**Figure 4a,b and Figure S3a,b**) and this led to an upregulation of the ribosomal associated cellular component and molecular function identified by GO analysis (**Figure 4c,d and Figure S3c,d**). In contrast, autophagy deficiency (WT vs Atg7 cKO and *App^NL-F/NL-F^* vs Atg7 cKO x *App^NL-F/NL-F^*) downregulates ribosomal proteins and their corresponding GO processes (**Figure 4e, g, h and Figure S3e, g, h**). Interestingly, the combination of Aβ amyloidosis and autophagy deficiency reduced the ribosomal associated cellular component and molecular function in *Atg7 cKO x App^NL-F/NL-F^* mice compared to WT (**Figure S3i)**. In addition, the upregulated transmembrane transporter activity pathways, driven by autophagy-deficiency (**Figure 4h**), is in line with an upregulation of cAMP-dependent protein kinase components and voltage-gated potassium channel subunit beta-2 (KCNAB2) (**Figure 3j-l**). However, while the transmembrane transporter activity pathways were to some extent reduced by Aβ amyloidosis in *Atg7 cKO x App^NL-F/NL-F^* mice (**Figure S4**), cAMP-dependent protein kinase components and KCNAB2 remained upregulated, indicating that other proteins may be involved in the Aβ induced reduction of transmembrane transporter activity pathways. These findings together suggest that autophagy deficiency increases cellular transport that may have implications for Aβ transport and secretion.

**Figure 4.**
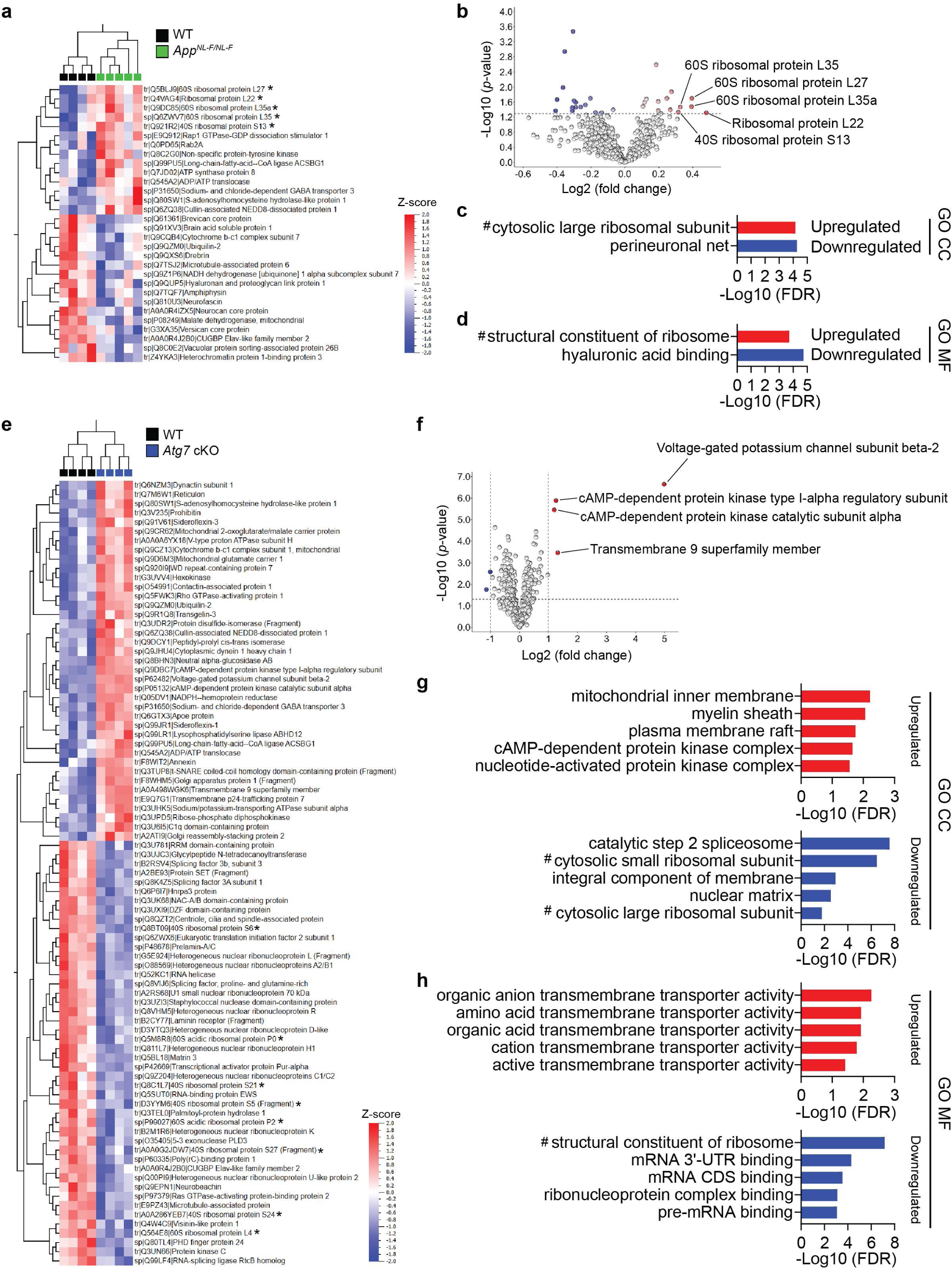
Aβ amyloidosis increases ribosomal translation revealed by MS and pathway analysis. (**A**) Heatmap of significantly (FDR < 0.05) altered proteins in App^NL-F/NL-F^ mice as compared to WT. (**B**) Volcano plot of the proteomes of WT and App^NL-F/NL-F^ mice wherein significantly upregulated ribosomal proteins are labeled. Dash line for y-axis indicates p = 0.05. (**C**) GO CC and (**D**) GO MF using significantly altered proteins and the most specific subclasses were listed and sorted by FDR. FDR of CC/MF less than 0.05 were selected. (**E**) Heatmap of significantly (FDR < 0.05) altered proteins in Atg7 cKO mice as compared to WT mice. (**F**) Volcano plot showing significantly upregulated proteins with fold change > 2. Dash line for y-axis indicates p = 0.05 and for x-axis indicates a two-fold change. (**G**) Top5 of GO CC and (**H**) GO MF using significantly altered proteins and the most specific subclasses were listed and sorted by FDR. FDR of CC/MF less than 0.05 were selected. GO: gene ontology; CC: cellular component; MF: molecular function; denotes ribosomal related GO CC or MF; * denotes ribosomal proteins.

### Autophagy deficiency in neurons induces programmed cell death and brain atrophies

Given the upregulation of KCNAB2, which has been linked to apoptosis in non-neuronal contexts [32], we next examined cell-death markers in autophagy-deficient hippocampus. Interestingly, receptor-interacting protein kinases (RIPK) 1 which plays a role in both apoptosis and necroptosis [35, 36], was increased in the pyramidal cell layer of CA1 in the autophagy-deficient mice as compared to autophagy-competent mice (**Figure 5a,c**), while the necroptosis marker RIPK3 was significantly increased in the CA3 stratum lucidum by immunohistochemistry, coinciding with synaptophysin 1 staining (**Figure 5b,d**). Immunoblotting confirmed increased RIPK1, but not RIPK3, in hippocampal homogenates from autophagy-deficient mice (**Figure 5e-g**). Hence, the increase in RIPK3 appears to be specific for the CA3 region. Interestingly, cleaved caspase-3, an apoptosis marker, accumulated in CA1 pyramidal cells upon deletion of autophagy, especially in *Atg7 cKO x App^NL-F/NL-F^* mice (**Figure 5h,i**).

**Figure 5.**
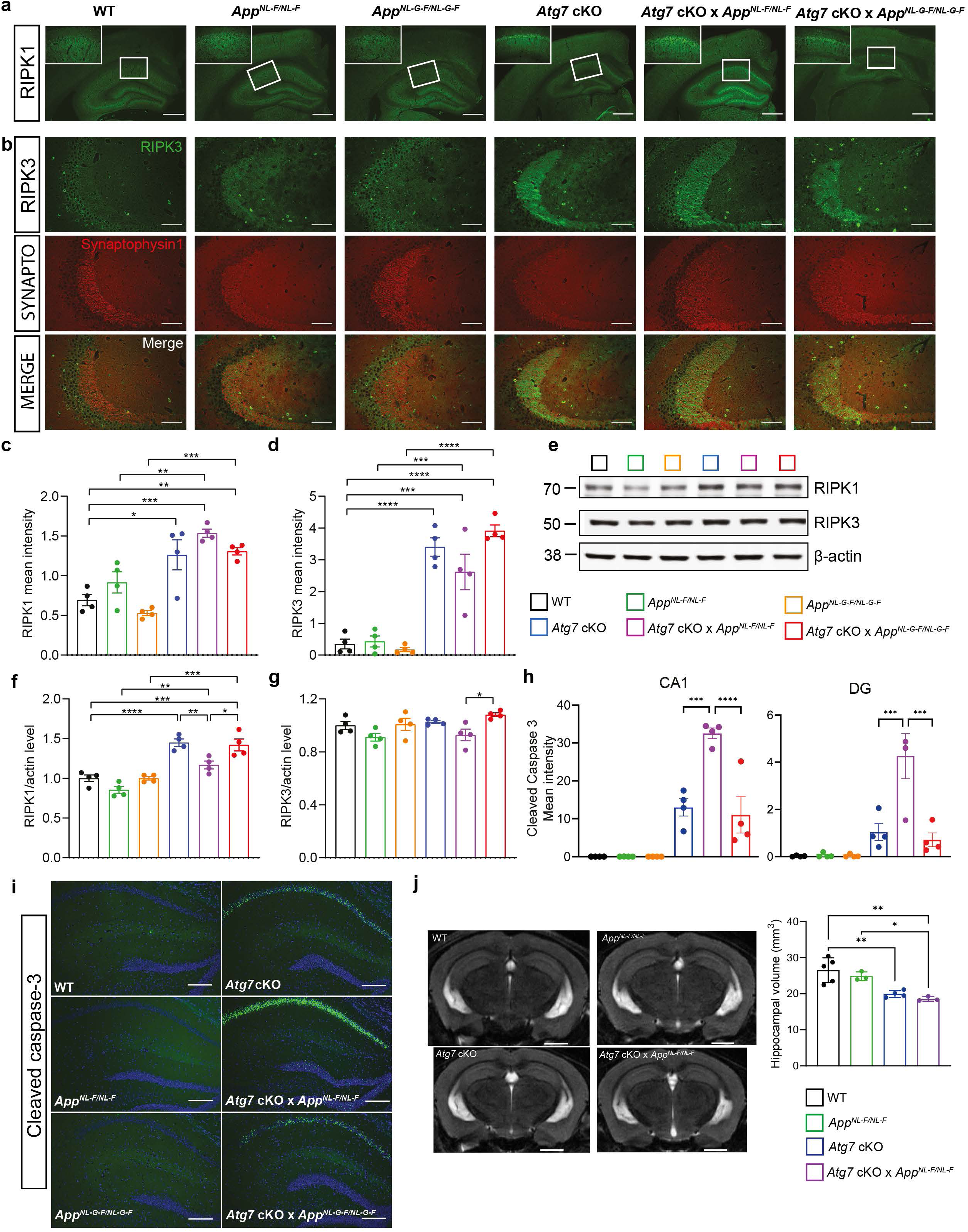
Activated programmed cell death and brain atrophy in hippocampus of autophagy-deficient mice. (**A**) Immunohistochemistry of RIPK1 and (**B**) double immunostaining of RIPK3 and synaptophysin 1 in hippocampus of 16-18 months old WT, App^NL-F/NL-F^, App^NL-G-F/NL-G-F^, Atg7 cKO, Atg7 cKO x App^NL-F/NL-F^, Atg7 cKO x App^NL-G-F/NL-G-F^ mice. (**C**) Quantification of the RIPK1 mean intensities in pyramidal cell layer of hippocampal CA1. (**D**) Quantification of the RIPK3 in stratum lucidum of the hippocampal CA3. (n = 4, *p < 0.05, **p < 0.01, ***p < 0.001, ****p < 0.0001). (**E**) Immunoblotting of RIPK1 and RIPK3 in hippocampal homogenates of 18 months old WT, App^NL-F/NL-F^, App^NL-G-F/NL-G-F^, Atg7 cKO, Atg7 cKO x App^NL-F/NL-F^, Atg7 cKO x App^NL-G-F/NL-G-F^ mice. The levels of RIPK1 (**F**) and RIPK3 (**G**) were quantified by densitometry. (n = 4, *p < 0.05, **p < 0.01, ***p < 0.001, ****p < 0.0001). (**H-I**) Immunohistochemistry of cleaved caspase-3 in hippocampus of 18 months old WT, App^NL-F/NL-F^, App^NL-G-F/NL-G-F^, Atg7 cKO, Atg7 cKO x App^NL-F/NL-F^, Atg7 cKO x App^NL-G-F/NL-G-F^ mice, with quantification of the mean intensities in pyramidal cell layer of hippocampal CA1 and DG. (n = 4, *p < 0.05, **p < 0.01). (**J**) Magnetic resonance imaging (MRI) of 22 months old WT, App^NL-F/NL-F^, Atg7 cKO, and Atg7 cKO x App^NL-F/NL-F^ mice, with quantification of hippocampal volume (n = 3-5, *p < 0.05, **p < 0.01). Scale bars, 500 µm (a), 100 µm (b), 200 µm (i), 1500 µm (j). Data in (c,d,f,g,h,j) were analyzed by One-way ANOVA test followed by Tukey’s multiple comparisons test. Data are represented as mean ± SEM., DG: dentate gyrus. Original blots shown in Supplementary files 2.

To further explore whether the increased cell death in autophagy deficient mice causes neurodegeneration and possible atrophies, we performed magnetic resonance imaging (MRI). Indeed, a clear reduction in hippocampal volume was observed in both *Atg7* cKO and *Atg7* cKO x *App^NL-F/NL-F^* mice compared to WT and *App^NL-F/NL-F^* mice (**Figure 5j**). These results suggest that autophagy deficiency induces programmed cell death and neurodegeneration.

### Autophagy deficiency in neurons leads to decreased anxiety and memory impairment which is exacerbated by Aβ amyloidosis in the Atg7 cKO x *App^NL-G-F^* mice but ameliorated in the Atg7 cKO *x App^NL-F^* mice

Given the reduction of extracellular Aβ deposits, increased PKA subunit levels, cell death signaling, and hippocampal brain atrophies, we examined the impact of autophagy deficiency on behavior and memory. Interestingly, both *Atg7* cKO and *Atg7 cKO x App^NL-G-F/NL-G-F^* mice exhibit thigmotaxis behavior in the open field (OF) test, whereas the *Atg7 cKO x App^NL-F/NL-F^* mice behave similarly to autophagy-competent mice (**Figure 6a**). The *Atg7 cKO x App^NL-G-F/NL-G-F^* mice entered the center of the arena less frequently and spent more time at the border of the arena, repeatedly following the same direction of movement (**Figure 6b and Figure S4a,b**). Conversely, the locomotor activity of *Atg7 cKO x App^NL-F/NL-F^* mice was similar to WT mice including total distance traveled and velocity (**Figure 6c and Figure S4c**). Severe thigmotaxis behavior indicates that the *Atg7 cKO x App^NL-G-F/NL-G-F^* mice either exhibit more anxiety or have less curiosity to explore the open area. We used the elevated plus maze (EPM) to investigate if autophagy-deficiency induced increased anxiety. The *App^NL-G-F/NL-G-F^*, *Atg7* cKO and *Atg7 cKO x App^NL-G-F/NL-G-F^* mice more frequently visited the open arms and spent more time in the open arms as compared to WT mice. This behavior was especially pronounced in the *Atg7 cKO x App^NL-G-F/NL-G-F^* mice indicating that these mice exhibit less anxiety (**Figure 6d-f and Figure S4d-f**). To validate whether the thigmotaxis behavior in *Atg7* cKO and *Atg7 cKO x App^NL-G-F/NL-G-F^* mice observed in OF were caused by less curiosity, we performed object interaction (OI) test and indeed these two mouse groups interact significantly less with the objects as compared to the other groups (**Figure 6g,h**). In addition, the marble burying (MB) test clearly showed that the number of marbles buried were significantly lower in *Atg7 cKO x App^NL-G-F/NL-G-F^* mice as compared to WT and *Atg7* cKO mice (**Figure 6i,j**). Moreover, the *Atg7 cKO x App^NL-G-F/NL-G-F^* mice did not express interest in the marbles or digging bedding material, but rather repetitively moved along the edge of the arena (**video**). Thus, combination of Arctic-Aβ pathology and autophagy-deficiency in the *Atg7 cKO x App^NL-G-F/NL-G-F^* mice led to decreased anxiety, less curiosity and autistic-like behavior which was partially mitigated in the *Atg7 cKO x App^NL-F/NL-F^* mice.

**Figure 6.**
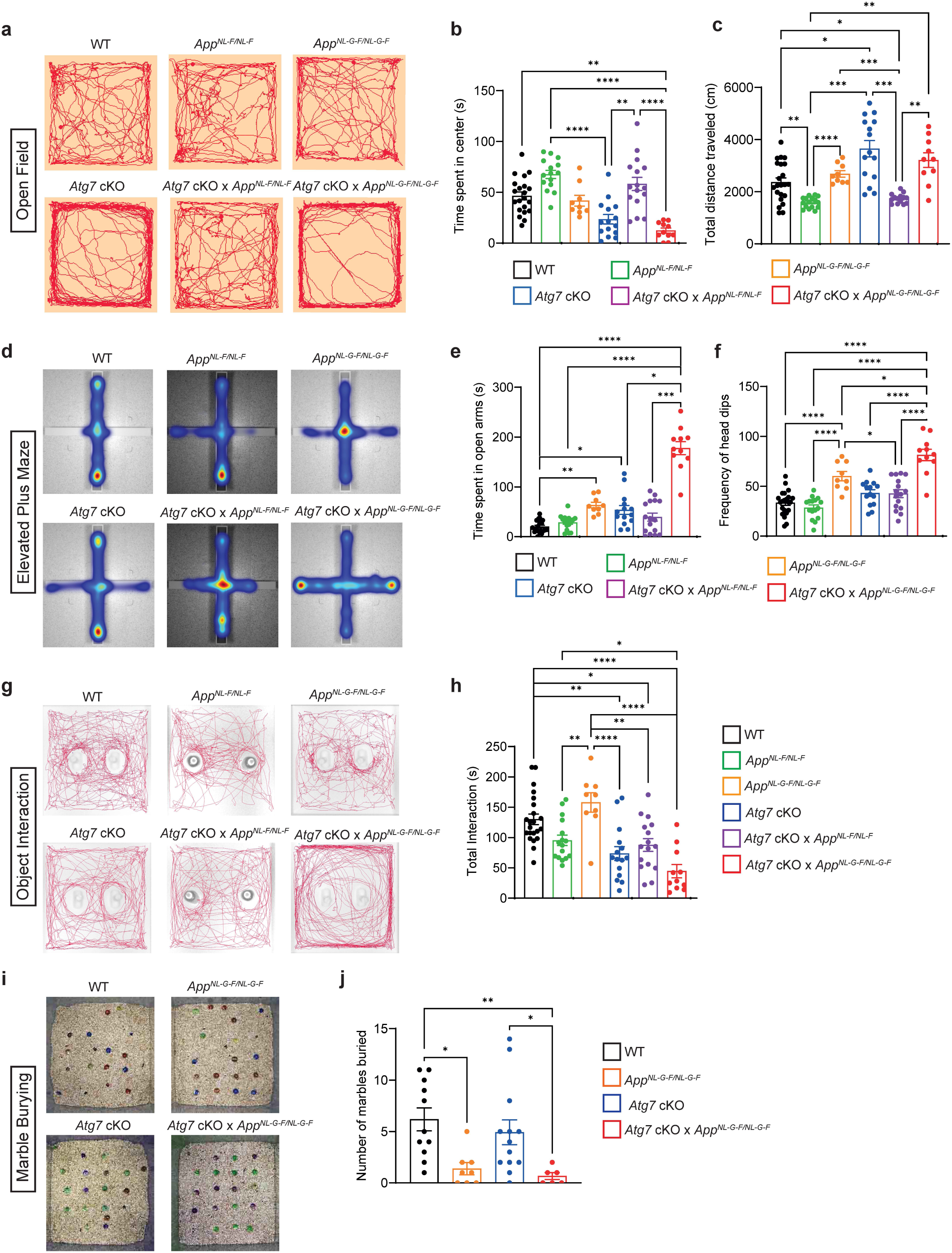
Decreased exploratory drive and anxiety, but autistic-like behavior in autophagy-deficient App^NL-G-F/NL-G-F^ mice. (**A**) Representative track images of OF test from 16-17 months old WT (n = 22), App^NL-F/NL-F^ (n = 16), App^NL-G-F/NL-G-F^ (n = 9), Atg7 cKO (n = 15), Atg7 cKO x App^NL-F/NL-F^ (n = 16), Atg7 cKO x App^NL-G-F/NL-G-F^ (n = 11) mice, and quantification of (**B**) time spent in center and (**C**) total distance traveled. (*p < 0.05, **p < 0.01, ***p < 0.001, ****p < 0.0001). (**D**) Representative track heatmaps of EPM test from 16-17 months old WT (n = 22), App^NL-F/NL-F^ (n = 16), App^NL-G-F/NL-G-F^ (n = 9), Atg7 cKO (n = 15), Atg7 cKO x App^NL-F/NL-F^ (n = 16), Atg7 cKO x App^NL-G-F/NL-G-F^ (n = 11) mice, and quantification of (**E**) time spent in open arms and (**F**) frequency of head dips. (*p < 0.05, **p < 0.01, ***p < 0.001, ****p < 0.0001). (**G**) Representative track images of OI test from 16-17 months old WT (n = 22), App^NL-F/NL-F^ (n = 16), App^NL-G-F/NL-G-F^ (n = 9), Atg7 cKO (n = 15), Atg7 cKO x App^NL-F/NL-F^ (n = 16), Atg7 cKO x App^NL-G-F/NL-G-F^ (n = 11) mice, and quantification of (**H**) total interactions. (*p < 0.05, **p < 0.01, ****p < 0.0001). (**I**) Representative images of left-over marbles after 30 min MB test from 16-17 months old WT (n = 11), App^NL-G-F/NL-G-F^ (n = 9), Atg7 cKO (n = 13), Atg7 cKO x App^NL-G-F/NL-G-F^ (n = 7) mice, and quantification of (**J**) number of marbles buried. (*p < 0.05, **p < 0.01). Outliers were identified by Grubbs (Alpha = 0.05); Data in (f,h) were analyzed by one-way ANOVA followed by Tukey’s multiple comparisons test; Data in (b,e,j) were analyzed by Kruskal-Wallis test followed by Dunn’s multiple comparisons test; Data in (c) were analyzed by Brown-Forsythe ANOVA test followed by Dunnett’s T3 multiple comparisons test. Data presented as mean ± SEM.

Memory and cognitive function were assessed using modified Y-maze and Morris water maze (MWM) tests. The *Atg7 cKO x App^NL-G-F/NL-G-F^* mice explored the old arm in the modified Y-maze test to a higher degree (**Figure 7a,b**), and they entered and spent less time in target quadrant at the MWM probe test as compared to WT mice (**Figure 7c-f and Figure S4g**). However, the swimming velocity of *Atg7 cKO x App^NL-G-F/NL-G-F^* mice is lower than that of WT mice which may be explained by less anxiety (**Figure 7g**). These results suggest that severe Aβ pathology combined with autophagy deficiency exacerbates memory impairment and autistic-like behavior.

**Figure 7.**
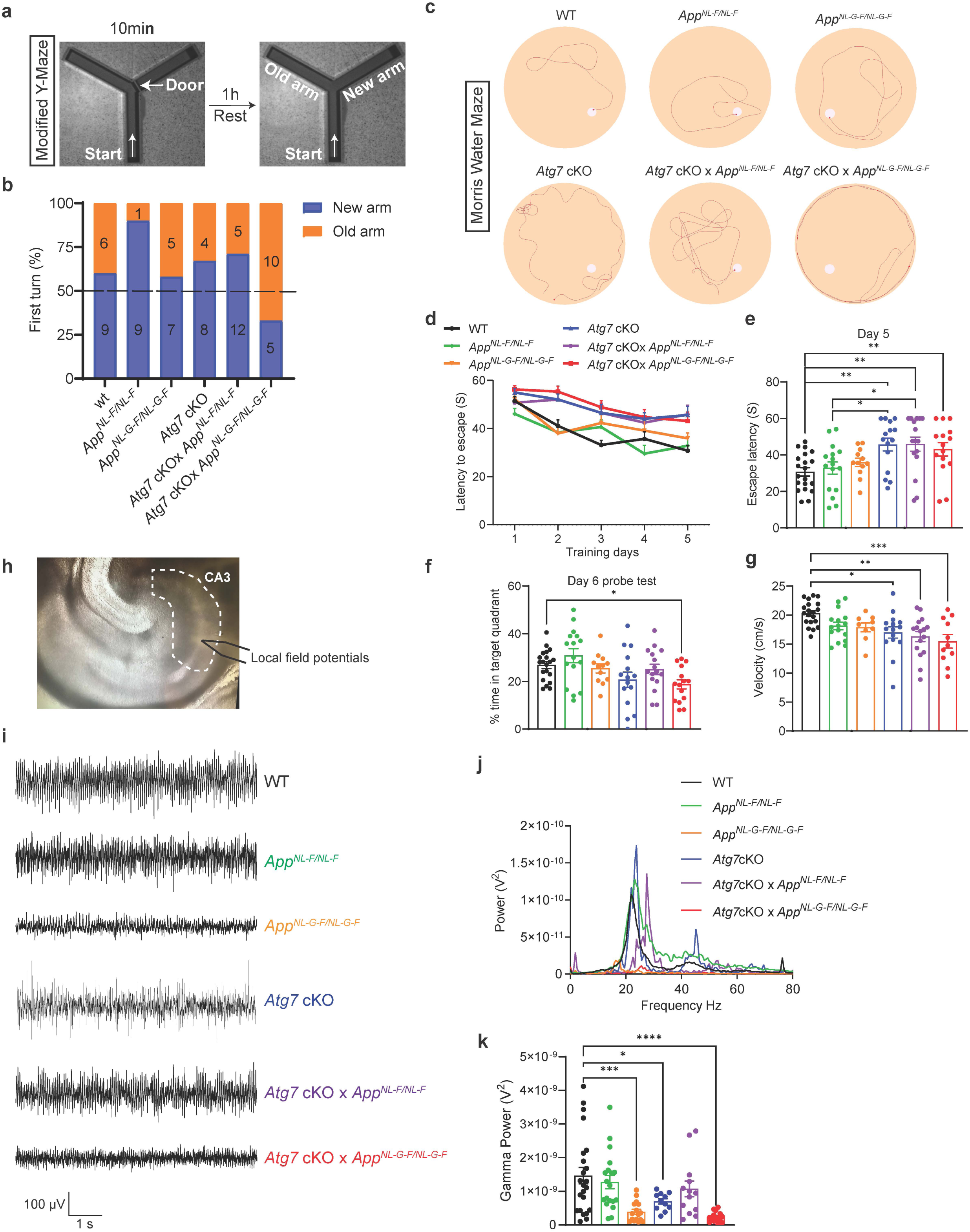
Memory impairment and disrupted hippocampal gamma oscillatory activity in autophagy-deficient App^NL-G-F/NL-G-F^ mice. (**A**) Protocol for modified Y-maze was showing first 10 min of habituation with one arm closed and opened the closed arm (New arm) after one hour rest to see which arm the mice first entered. (**B**) Number of mice first entered old arms and new arms were compared among 16-17 months old WT (n = 15), App^NL-F/NL-F^ (n = 10), App^NL-G-F/NL-G-F^ (n = 12), Atg7 cKO (n = 12), Atg7 cKO x App^NL-F/NL-F^ (n = 17), Atg7 cKO x App^NL-G-F/NL-G-F^ (n = 15). (**C**) The Day 5 representative track images of MWM test from 17-18 months old WT (n = 20), App^NL-F/NL-F^ (n = 16), App^NL-G-F/NL-G-F^ (n = 12), Atg7 cKO (n = 15), Atg7 cKO x App^NL-F/NL-F^ (n = 16), Atg7 cKO x App^NL-G-F/NL-G-F^ (n = 15) mice were presented, and (**D**) latency to escape for five days of training, (**E**) day 5 escape latency, (**F**) percentage of time in target quadrant and (**G**) velocity in Day 6 probe test were quantified. (*p < 0.05, **p < 0.01, ***p < 0.001). (**H**) Representative diagram and (**I**) traces of hippocampal gamma oscillatory activity with (**J**) their respective power spectrum. (**K**) Integrated power of hippocampal gamma oscillatory activity of 24 months old WT, App^NL-F/NL-F^, App^NL-G-F/NL-G-F^, Atg7 cKO, Atg7 cKO x App^NL-F/NL-F^, Atg7 cKO x App^NL-G-F/NL-G-F^ mice were quantified. The outliers were identified by Grubbs (Alpha = 0.05); Data in (e,f,g,k) were analyzed by one-way ANOVA followed by Tukey’s multiple comparisons test; Data are represented as mean ± SEM.

### Neuronal autophagy deficiency impairs gamma oscillations

The observed memory and behavior changes indicated altered neural circuit activity, hence we measured gamma oscillation in hippocampal slices of the different mice. Indeed, kainate-induced gamma oscillations were reduced in hippocampal slices from *Atg7* cKO, *App^NL-G-F/NL-G-F^* and *Atg7 cKO x App^NL-G-F/NL-G-F^* mice compared to WT mice, while *App^NL-F/NL-F^* and *Atg7 cKO x App^NL-F/NL-F^* mice showed no significant changes (**Figure 7h-k**). These findings indicate that severe Aβ pathology impairs gamma oscillations and synaptic function, potentially explaining the exacerbated behavior phenotype in *Atg7 cKO x App^NL-G-F/NL-G-F^* mice.

## Discussion

In this study, we investigated the role of autophagy in Aβ metabolism and its broader implications in AD pathology using two *App* knock-in mouse models, *App^NL-F/NL-F^* and *App^NL-G-F/NL-G-F^*. We have previously shown that deletion of autophagy in excitatory neurons in APP23 mice resulted in reduced extracellular Aβ plaque deposition [27]. To eliminate the influence of APP overexpression [37] on these findings, we here crossed *Atg7* cKO with both *App^NL-F/NL-F^* and *App^NL-G-F/NL-G-F^* mice, which exhibit robust Aβ pathology at physiological APP levels, with the pathology being even more pronounced in the *App^NL-G-F/NL-G-F^* mice [28]. Our results show that autophagy deficiency in excitatory neurons significantly reduces extracellular Aβ plaques, enhances EV release, and induces programmed cell death leading to hippocampal atrophies, impaired gamma oscillations, and behavioral deficits, highlighting the direct influence of autophagy on several different aspects of AD pathology.

Our findings reveal that both the *Atg7 cKO x App^NL-F/NL-F^* and *Atg7 cKO x App^NL-G-F/NL-G-F^* mice had drastically reduced extracellular deposition of Aβ plaques. While this reduction in extracellular Aβ plaque load has previously been reported in *Atg7 cKO* x APP23 mice and associated with increased iAβ accumulation [27], we oppositely observed reduced iAβ levels in the cortex and hippocampus of *Atg7 cKO x App^NL-F/NL-F^* mice whereas no alterations in iAβ in *Atg7 cKO x App^NL-G-F/NL-G-F^* mice were observed, suggesting a distinct underlying mechanism [27]. Given that *App^NL-G-F/NL-G-F^* mice produce a much higher degree of oligomerization-prone Arctic Aβ, which accumulates much earlier, and that APP23 has an exaggerated APP production, this difference in iAβ accumulation between APP23 and *App* knock mice could be due to either Aβ alloform or APP overexpression in the APP23 mice. Because the *App^NL-G-F^* model differs from *App^NL-F^* in both Aβ alloform and total Aβ burden, our design cannot dissociate these two contributions, and the differential phenotypes should be interpreted as the combined effect. The decreased intracellular Aβ in *Atg7 cKO x App^NL-F/NL-F^* mice suggests that Aβ is being redirected rather than simply retained. While increased secretion of free soluble Aβ could account for this, such a mechanism would be expected to promote plaque deposition, which was not observed. Therefore, we explored whether the inflicted autophagy dysfunction would result in changes in EV-mediated release of Aβ content, as autophagy is closely linked to exosome biogenesis. Our previous immunoelectron microscopy studies indicated that autophagy deficiency in APP23 mice altered intracellular vesicle-mediated Aβ trafficking by reducing the number of Aβ-containing vesicles in MVBs [38] suggesting that small EVs (exosomes) derived from MVBs may be involved in the trafficking and release of Aβ. Here, we show that both Aβ pathology and autophagy deficiency shift the size distribution of EVs. The presence of LC3-II and p62 detected in the EVs further show that autophagy is involved in this EV biogenesis and notably autophagy deficiency also causes a change in LC3-II and p62 protein profile of EV-content. Additionally, as a recent study showed clear EV size differences depending on the type of cellular origin [38], changes in EV size could potentially be due to more astrocyte-derived small EVs being present in WT mice whereas *App^NL-F/NL-F^*, *Atg7* cKO, and *Atg7 cKO x App^NL-F/NL-F^* mice may have relatively more neuronal-, microglial-, or oligodendrocyte-derived small EVs.

To specifically investigate the role of autophagy in neuronal EV release, we used primary neurons from autophagy-competent and autophagy-deficient mice. Interestingly, we found increased EV release from autophagy-deficient neurons aligning with previous studies [39]. However, we did not observe any significant changes in Aβ loading into EVs. Given that our previous studies showed reduction of Aβ in MVBs [40], this suggests either an alternative pathway of Aβ vesicle-release, for example microvesicles, or a higher turnover of exosomes diminishing the Aβ content of the MVBs. There is currently no available method to distinguish exosomes from microvesicles, which may explain the differing Aβ content observations between our current study of EVs and our previous study of MVBs (exosome biogenesis) [40]. Conversely, other studies have shown an increase in Aβ content in EVs upon pharmacological manipulation of autophagy [41]. However, those results were observed by utilizing the autophagy inhibitors bafilomycin or chloroquine which acts on the fusion between autophagosomes and lysosomes, thereby creating a buildup of autophagosomes. Oppositely, the Atg7 KO abolishes the formation of autophagosomes, potentially explaining the differing results. Nevertheless, our findings highlight a distinct effect of autophagy inhibition on EV abundance, potentially affecting cell-to-cell propagation of Aβ and uptake in microglia.

To investigate underlying cellular mechanisms of altered Aβ metabolism induced by autophagy deficiency, we isolated CA1 pyramidal cell layers, using laser microdissection and mass spectrometry, and identified 2753 proteins which revealed increased cellular transport but decreased protein translation. Interestingly, these changes were ameliorated by mild Aβ amyloidosis. Notably, reticulon proteins, which inhibit Aβ production by reducing BACE1 [42], were elevated in autophagy-deficient mice, potentially contributing to the reduced Aβ plaque deposition in autophagy-deficient *App* KI mice [29, 42]. However, BACE1 was not detected in our analysis but we previously reported no change in BACE1 levels in autophagy deficient APP23 mice compared to APP23 mice [27]. Furthermore, voltage-gated potassium channel subunit beta-2 (KCNAB2) was exceptionally upregulated in autophagy-deficient mouse hippocampus which has previously shown to result in increase of apoptosis related cleaved caspase 9 and cleaved PARP [32] (upstream and downstream of cleaved caspase 3), suggesting a direct connection to the observed increase in apoptotic markers in especially the hippocampus of *Atg7 cKO x App^NL-F^* mice. In support of this, we observed a significant reduction in hippocampal volume in *Atg7* cKO, and *Atg7 cKO x App^NL-F/NL-F^* mice. In addition, KCNAB2 is upregulated in brain-derived EVs from patients with chronic traumatic encephalopathy [41] suggesting a potential link between KCNAB2 upregulation and increased EV abundance observed this study. Previous studies analyzing synaptic density revealed decreased synaptophysin 1 in CA3 mossy fibers of autophagy deficient mice indicating neurodegeneration [15–17]. Here, we could further demonstrate an increased necroptotic signaling in CA3, evidenced by elevated RIPK3, and apoptotic signaling in CA1, evidenced by elevated RIPK1 and cleaved caspase-3 levels. Interestingly, cleaved caspase-3 was increased in *Atg7 cKO x App^NL-F/NL-F^* mice while RIPK1 was increased in *Atg7 cKO x App^NL-G-F/NL-G-F^* mice, again indicating an Aβ alloform specific effect. Recently necroptosis has been implicated in cell death in AD [43]. These activated programmed cell death pathways, together with the disrupted proteostasis, in autophagy-deficient neurons, likely contribute to synaptic dysfunction and the observed impaired neuronal networks, affecting behavior and memory. Furthermore, we also observed a significant upregulation of the Protein Kinase A subunits PRKAR1A and PRKACA in autophagy deficient mice, which have previously been connected to anxiety, fear, and memory [33].

Our behavior assessment revealed that autophagy deficiency in excitatory neurons led to the development of autistic-like symptoms and memory impairment, exacerbated when autophagy was deleted in the *App^NL-G-F/NL-G-F^* mice and mitigated in autophagy-deficient *App^NL-F/NL-F^* mice. Previous studies have linked *Atg7* deletion in excitatory neurons to autistic-like spine pruning deficit, a potential cause for autistic-like behavior [44], and to the behavior deficit caused by the disruption of neurotransmission [45]. Surprisingly, our elevated plus maze analysis showed reduced anxiety in autophagy-deficient, particularly *Atg7 cKO x App^NL-G-F/NL-G-F^* mice, possibly reflecting reduced anxiety observed in moderate/severe dementia [46, 47]. Interestingly, the milder Aβ pathology in autophagy-deficient *App^NL-F/NL-F^* mice appeared to ameliorate some behavioral deficits, suggesting that mild Aβ pathology may, to some extent, counterbalance the adverse effect driven by autophagy-deficiency. For example, Aβ challenge has previously shown to inhibit Protein kinase A activity [48], potentially impacting behavior depending on the various affinity to Protein kinase A of the Aβ alloform in *App^NL-F/NL-F^* versus *App^NL-G-F/NL-G-F^* mice. To elucidate the underlying causes of the behavior deficit at the synapse and circuit level, we investigated kainate-induced gamma oscillation, crucial for cognitive processes, in autophagy-deficient *App* knock-in mice. A continuing decrease in gamma oscillation power, already from two months-of-age, has been shown in the *App^NL-G-F/NL-G-F^* mice [49]. Consistently, we found that gamma oscillation power is significantly decreased in 24-months-old *App^NL-G-F/NL-G-F^* mice, and worsened by autophagy deficiency, correlating with the severe behavior deficits. In contrast, the gamma oscillation power remained unchanged in *Atg7 cKO x App^NL-F/NL-F^* mice, correlating to their improved behavior phenotype. Noteworthy, autophagy deficiency per se was enough to impair gamma oscillations and memory and cognition, highlighting the importance of a functioning autophagy in a healthy brain.

## Conclusion

In summary, our study underscores the multifaceted role of autophagy in Aβ metabolism, neuronal health, and behavior. Autophagy deficiency reduces extracellular Aβ plaques, alters EV release, and induces programmed cell death, leading to neurodegeneration and behavioral deficits. These findings also highlight how Aβ severity, or alloform, can result in vastly diverse outcomes of disease pathology. This study further strengthens the potential of therapeutic targets within autophagic and EV pathways for mitigating AD progression.

## Methods

### Animals

*Atg7^flox/flox^* mice [50] were provided by Dr. Komatsu, CaMKII-*Cre* mice [29] were provided by Dr. Shigeyoshi Itohara (RIKEN Brain Science Institute) and Nestin-*Cre* mice were purchased from Jackson Laboratory [31]. *App^NL-F^* and *App^NL-G-F^* mice have previously been described [28]. Ethical permissions for the mice used with ID 407 was obtained from Linköping ethical committee and ID 12570-2021 was obtained from Stockholm animal ethical board. Mice were kept under 12:12 light-dark cycle and the food and water were available with *ad libitum*. Equal numbers of males and females were used, and no sex differences were observed in primary outcomes.

### Mouse brain collection

The mice were anesthetized with isoflurane, perfused with PBS through cardiac perfusion and the mouse brains were collected. For immunohistochemical analysis, the mouse brains were fixed in 10% formalin solution (Merck Millipore, Cat. HT501128). For immunoblot analysis, the mouse brains were dissected into cortex and hippocampus. For LMD, the brain tissues were fixed in Tissue-Tek OCT compound (Sakura Finetek) on dry ice and kept at -80°C.

### Primary neuron culturing and medium collection

Embryos were separated from E16-17 of WT, *App^NL-F/NL-F^*, *Atg7^flox/flox^*; Nestin*-Cre* and *Atg7^flox/flox^*; Nestin*-Cre* x *App^NL-F/NL-F^* mice and each embryo was genotyped separately. The heads of embryos were dissected under the microscope. The cells from cortex and hippocampus were co-cultured in the Poly-D-lysine (Sigma-Aldrich, Cat. P6407) coated six well plates (4.5 × 10^5^ cells/well) with neurobasal medium (Thermo Fisher Scientific, Cat. 21103049) 97% + B-27 (Thermo Fisher Scientific, Cat. 17504044) 2% + Glutamax (Thermo Fisher Scientific, Cat. 35050038) 1% after cell counting by a hematocytometer. At DIV12, the conditioned medium was collected and centrifuged at 2,000 g for 10 minutes at 4 °C before storing the supernatant at -80 °C for further EV isolation. Meantime, the neurons were resuspended by TrypLE Express Enzyme (1X) (Gibco, Cat. 12604013) and counted by a hematocytometer for EVs normalization.

### EV isolation

EVs were isolated from fresh frozen brain tissue and conditioned media of primary neuron cultures. Brain tissue was separated into left and right hemispheres of the cortex or both hemispheres for the hippocampus. EVs were liberated as previously described [30], using differential ultracentrifugation. In brief, tissue was dissociated using papain (20 units/ml, 15 min at 37 °C, Sigma-Aldrich) and spun at 300 g for 10 minutes at 4 °C to remove large tissue debris. The supernatant was then filtered through a 40 µm mesh filter (BD Biosciences) and was spun at 2,000 g for 10 minutes at 4 °C to further remove cells and cell debris. Following this, brain-derived and primary neuron-derived EVs were isolated in similar manner. The crude EVs were spun at 10, 000 g for 30 minutes at 4 °C in a SS-34 rotor (Thermo Fisher Scientific, Cat. 28020TS) and the subsequent supernatant for 100, 000 g for 120 minutes at 4 °C in a 70 Ti rotor (Beckman, Cat. 337922). The EV pellet was washed with PBS and spun again at 100, 000 g for 120 minutes at 4 °C. The final EV pellet was re-suspended in ∼200 µL PBS and stored at -80 °C until further quantification by NTA, ELISA or immunoblotting.

### EV protein determination by Quant-iT Protein Assay

Total protein concentration from EVs was determined before the addition of lysis buffer to prevent interference with the assay. The Quant-iT Protein Assay (Life Technologies) was performed following the manufacturer’s instructions. The assay was read at excitation/emission 470/570 nm using a Spark 10M multimode microplate reader.

### EV abundance by Nanosight NS300

Nanosight NS300 (Malvern Panalytical) is a nanoparticle tracking analyzer, utilizing Brownian motion to measure size and concentration of particles, such as EVs. Samples were diluted to 1ng/µl total EV protein in filtered PBS. For each sample, five 30s videos were captured and analyzed with a detection threshold of 4 and camera setting of 16. EV concentration was later normalized per mg tissue (for brain-derived EVs) and per million cells (for primary neuron-derived EVs).

### Aβ42 ELISA

After determination of the protein content, the EV samples were suspended to a final volume of 200 µL with a 1:5 ratio of PBS to RIPA buffer (50 mM Tris-HCl, 150 mM NaCl, 1% Triton X100, 0.5% sodium deoxycholate, 0.1% SDS, 40 µL/mL PhosStop (Roche) phosphatase inhibitor, and 10 µL/mL Halt protease inhibitor (Thermo Fisher Scientific)), and then vigorously vortexed to lyse the EVs. Aβ42 ELISA was performed following manufacturer’s instructions (Wako, Cat. 296-664401). The absorbance was read at 450 nm using a VersaMax microplate reader.

### Immunoblot analysis

Fresh frozen mouse brain tissues were homogenized in RIPA Lysis and Extraction Buffer (Thermo Fisher Scientific, Cat. 89901) with 1:100 dilution of protease inhibitors (G-Biosciences, Cat. 786-433) and phosphatase inhibitors (Sigma-Aldrich, Cat. P0044). The supernatant was collected after centrifugation at 53,000 rpm for 30 min at 4 °C and the protein concentrations were measured by Pierce™ BCA Protein Assay Kit (Thermo Fisher Scientific, Cat. 23225). The brain homogenates were mixed with 4x Laemmli sample buffer (Bio-Rad Laboratories, Cat. 1610747) and β-Mercaptoethanol and boiled at 95 °C for three min. 20-25 μg proteins were loaded onto 4-20% SDS-PAGE for separation and transferred to nitrocellulose membranes. The nitrocellulose membranes were blocked with 5% skim milk and were incubated with primary antibodies, anti-RIPK1 (1:1,000, BD Biosciences, Cat. 610459), anti-RIPK3 (1:500, Santa Cruz Biotechnology, Cat. 374639) and anti-β-actin (1:1,000, Sigma-Aldrich, Cat. A2228) overnight at 4 °C. The following day, nitrocellulose membranes were incubated with secondary antibodies, Donkey anti-rabbit (1:10,000, Li-Cor, Cat. 926-32213) or Goat anti-mouse (1:10,000, Li-Cor, Cat. 926-68070) for one hour at room temperature. Images were acquired by an Odyssey CLx fluorescence imaging system (Li-Cor) and were analyzed using Image Studio Lite (Li-Cor) software.

EVs samples prepared for immunoblotting were lysed in RIPA buffer followed by vigorous vortexing. 15 µL of samples were mixed with 5 µL 4x Laemmli loading buffer and dithiothreitol, heated at 95°C for 5 minutes, and then loaded into a 4-20% SDS ClearPage gel. Gels were transferred onto nitrocellulose membrane (Invitrogen) using the iBlot2 system (Thermo Fisher Scientific). To ensure equal loading of the samples, gels were stained with a Coomassie protein stain (InstantBlue, Expedeon). Blots were developed with a series of antibodies as indicated: anti-flotillin-1 (1:1,000, BD Transduction Laboratories, Cat. 610820), anti-CD63 (1:500, Santa Cruz Biotechnology, Cat. SC-5275), anti-CD81 (1:500, Santa Cruz Biotechnology, Cat. sc-166029), anti-synaptophysin 1 (1:1,000, Synaptic Systems, Cat. 101011), anti-calnexin (1:500, Thermo Fisher Scientific, Cat. MA3-027), anti-calreticulin (1:1,000, Novus Biologicals, Cat. NB600-101), anti-p62 (1:1,000, Cell Signaling Technology, Cat. 5114), or anti-LC3A antibody (1:1,000, Novus Biologicals, Cat. NB100-2331). Goat anti-mouse HRP or goat anti-rabbit HRP (Dako) were used at a 1:2,000 dilution as a secondary antibody. Blots were visualized using SuperSignal West Femto Chemiluminescent Substrate (Thermo Fisher Scientific) on a ChemiDoc MP imaging system (Bio-Rad Laboratories).

### Immunohistochemical analysis

Four μm thick paraffin embedded sections were immunostained using Aβ antibodies, anti-human amyloid β (N)(82E1) (1:2,000, Immuno-Biological Laboratories, cat.10323) and anti-human amyloid β (1-42) (1:200, Immuno-Biological Laboratories, cat.18582). For Aβ immunostaining, tissue sections were treated with 90% formic acid for 5 min. For other antibodies, antigen retrieval was performed at 110 °C for 5 min if needed. After blocking, the slides were incubated with primary antibodies, anti-synaptophysin 1 (1:100, Synaptic Systems, Cat. 101002), anti-RIPK3 (1:500, Santa Cruz Biotechnology, Cat. 374639), anti-RIPK1 (1:200, Novus Biologicals, Cat. NBP1-77077) and anti-cleaved caspase-3 (Asp175) (1:200, Cell Signaling Technology, Cat. 9661) at 4 °C for overnight. The next day, slides were incubated with secondary antibodies, Alexa 546 goat anti-Rabbit (1: 1,000, Invitrogen, Cat. A11035), Alexa 488 goat anti-Rabbit (1:1,000, Invitrogen, Cat. A11034), Biotinylated goat anti-Rabbit IgG (1:200, Vector Laboratories, Cat. VEBA-1000) and Biotinylated goat anti-mouse IgG (1:200, Vector Laboratories, Cat. VEBA-9200) at room temperature for two hours. Biotinylated secondary antibodies were amplified with TSA Fluorescein System (Akoya Biosciences, Cat. NEL701A001KT). The nuclei were counterstained with Hoechst 33342 Solution (1:1,000, Thermo Fisher Scientific, Cat. 62249). The sections were imaged by the Nikon Eclipse E800 microscope with Nikon DS-Qi2 camera, and the quantifications of images were performed by ImageJ software.

### Immunolabeling and quantification of intracellular Aβ

Intracellular Aβ was stained and quantified as previously described [51]. Briefly, tissue sections were treated with 88% formic acid in 0.1M PBS for 8 min. Sections were washed with 0.25% Triton X followed by blocking with 3% goat serum (NGS, Jackson Immuno) and 0.25% Triton X for 1 h. The slides were then incubated with primary antibodies MOAB2 (1:600, Abcam, ab126649) or H31L21 (1:1000, Millipore, ABN78) against Aβ and NeuN, overnight under gentle agitation at 4 °C. Secondary antibodies were incubated for 1 h at room temperature under gentle agitation in the dark, washed, and mounted. Confocal microscopy was performed with a Leica TCS SP8 laser scanning confocal microscope with LAS X software. The Fiji 2 package of ImageJ was used for image analysis. Neuronal cell bodies were identified using NeuN, and the NeuN channel was then used as a mask for quantifying total fluorescence of intraneuronal Aβ signaling. The Analyze particle command was used, excluding large particles, to quantify the percentage area of NeuN that also had Aβ-signal.

### MRI

22-month-old mice (n = 3–5 per genotype) were anesthetized with 1.5–2% isoflurane, with anesthetic depth monitored using a breathing sensor, and positioned in a stereotaxic apparatus. Whole-brain MRI scans were acquired using a vertical-bore 9.4 T Bruker AVANCE 400WB imaging spectrometer equipped with a 250 mT m⁻¹ actively shielded gradient insert (Bruker BioSpin) and controlled by Paravision software. T2-weighted images were obtained using the following parameters: matrix size = 256 × 256 × 29; echo time (TE) = 53.5 ms; repetition time (TR) = 434.2 ms; flip angle = 180°; and field of view (FOV) = 16 × 16 × 0.5 mm. A total of 29 high-resolution coronal slices spanning the entire brain were collected, with a total acquisition time of 60 minutes per animal. Of these, eight slices encompassed the hippocampal formation (bregma −0.90 to −4.40 mm). Hippocampal regions were manually delineated using the paintbrush tool and used for volumetric analysis with InsightITK-SNAP software (version 2.2.0).

### Laser microdissection (LMD)

20-30 µm thickness sections were cut from frozen mouse hippocampal tissues using Leica3050CM cryostat (Leica Microsystems) at -21°C. The sections were placed on PEN membrane slides (Carl Zeiss, Cat. 415190-9041-000) and air dried for five min. The slides were placed in ice cold 70% ethanol for three min and washed with distilled water for five seconds. Afterwards, the slides were placed in toluidine blue (Sigma-Aldrich, Cat. 89640) for 30 seconds and washed with distilled water for 30 seconds followed by air drying. The CA1 pyramidal cell layers were micro-dissected using Leica LMD7000 (Leica Microsystems) and the micro-dissected tissues were collected in the tube containing Milli Q water to avoid losing pieces of tissues. Thereafter, the samples were dried using Speedvac and used for label-free MS.

### Label-free mass spectrometry analysis

#### Chemicals and Reagents

Acetonitrile (ACN), acetic acid (HAc), formic acid (FA) and ammonium bicarbonate (NH4HCO3) were obtained from Merck (Darmstadt, Germany). Protease inhibitor cocktail, n-octyl-β-D-glucopyranoside, phosphate buffered saline (PBS), and trifluoroacetic acid (TFA) were purchased from Sigma Aldrich (St. Louis, MO). For tryptic digestion iodoacetamide (IAA), urea and dithiothreitol (DTT) were obtained from Sigma Aldrich and trypsin (mass spectrometry grade) was obtained from Promega (Mannheim, Germany). Ultrapure water was prepared by Milli-Q water purification system (Millipore, Bedford, MA, USA).

#### Protein extraction

LMD samples from CA1 pyramidal cell layer of mouse hippocampus were lysed in 100 µL of lysis buffer (1% n-octyl-β-D-glucopyranoside, 6M urea, protease inhibitor cocktail) using a sonication probe for 60 seconds (3 mm probe, pulse 1 s, amplitude 30%). After sonication, the samples were sonicated for 60 min at 4°C. The cell lysates were clarified by centrifugation for 30 min (10,000 × g at 4°C) using a Sigma 2K15 ultracentrifuge (Sigma Laborzentrifugen GmbH, Osterode, Germany). The supernatant was collected and further processed.

#### On-filter tryptic digestion of proteins

The whole volume of extract was taken for digestion. 10 µL of 45 mM DTT was added to all samples and the mixtures were incubated at 50°C for 15 min, then cooled down to room temperature, 10 µL of 100 mM IAA was added and the mixtures were incubated for an additional 15 min at room temperature in darkness. An on-filter digestion protocol was used for tryptic digestion of the samples using 3 kDa Amicon® Ultra centrifugal filters (Merck Millipore). All centrifugation steps were carried out at 14,000×g throughout the protocol. The samples were transferred to spin filters which had been pre-washed with 250 µL of 20% ACN for 15 min and then 300 µL of water for 15 min. The samples were then centrifuged for 10 min to remove interfering substances. An additional volume of 200 µL of 20% ACN in 50 mM NH4HCO3 was added and the filters were spun for 15 min followed by 150 µL of 50 mM NH4HCO3, and centrifugation for another 10 min. Finally, a volume of 100 µL of 50 mM NH4HCO3 was added together with trypsin to yield a final trypsin/protein concentration of 2.5 % (w/w). The tryptic digestion was performed at 37°C overnight. The digests were spun through the filter for 20 min to collect the tryptic peptides. An additional volume of 100 µL of 20% ACN, 1% HAc was added, and the filters were spun for 10 min and pooled with the first tryptic peptide filtrate. The collected filtrates were vacuum centrifuged to dryness using a Speedvac system ISS110 (Thermo Fisher Scientific, Waltham, MA, USA).

#### Liquid chromatography (LC)-MS/MS

The samples were analyzed using a QExactive Plus Orbitrap mass spectrometer (Thermo Fisher Scientific, Bremen, Germany) equipped with a nano electrospray ion source. The peptides were separated by reversed phase liquid chromatography using an EASY-nLC 1000 system (Thermo Fisher Scientific). A set-up of pre-column and analytical column was used. The pre-column was a 2 cm EASY-column (1D 100 µm, 5 µm C18) (Thermo Fisher Scientific) while the analytical column was a 10 cm EASY-column (ID 75 µm, 3 µm, C18; Thermo Fisher Scientific). Peptides were eluted with a 150 min linear gradient from 4% to 100% acetonitrile at 250 nL min-1. The mass spectrometer was operated in positive ion mode acquiring a survey mass spectrum with resolving power 70,000 (full width half maximum), m/z = 400-1750 using an automatic gain control (AGC) target of 3×106. The 10 most intense ions were selected for higher-energy collisional dissociation (HCD) fragmentation (25% normalized collision energy) and MS/MS spectra were generated with an AGC target of 5×105 at a resolution of 17,500. The mass spectrometer worked in data-dependent mode.

#### Mass spectrometry data handling

The acquired data (RAW-files) were processed in MaxQuant 1.5.1.2 [52] and database searches were performed using the implemented Andromeda search engine. MS/MS spectra were correlated to a FASTA database containing proteins from Mus musculus extracted from the Uniprot database (release May 2021). A decoy search database, including common contaminants and a reverse database, was used to estimate the identification false discovery rate (FDR). An FDR of 1% was accepted. The search parameters included: maximum 10 ppm and 0.6 Da error tolerances for the survey scan and MS/MS analysis, respectively; enzyme specificity was trypsin; maximum one missed cleavage site allowed; cysteine carbamidomethylation was set as static modification and oxidation (M) was set as variable modification. The search criteria for protein identification were set to at least two matching peptides. Each sample was normalized to total label-free intensity. A two-tailed Student’s t-test was performed on the generated full protein expression list and a p-value < 0.05 was considered as statistically significant.

### Behavioral study

Batteries of behavioral tests were performed for 16-18 months old mice and the experimental procedures were conducted between 10:00 to 17:00 under white light. Before starting the experiments, all the mice were acclimatized to the experimental room for one hour. The apparatuses for OF, OI, EPM and modified Y-maze tests were cleaned with 70% ethanol prior to starting and between mice. The sequence of behavior tests (OF, OI, EPM, modified Y-maze, MB, MWM) were followed from the least stresses to the most. All the behavioral tests were recorded by video tracking system EthoVision XT 15 (Noldus Information Technology, The Netherlands).

#### Open field (OF)

The OF consisted of 45 × 45 cm^2^ open square arena. Mice were placed in the center of the arena and allowed to explore freely for five minutes. The time spent in 25 × 25 cm^2^ center square and the number of entries to the center, time spent in boarder, total distance traveled, and velocity were acquired and analyzed by EthoVision XT 15.

#### Object interaction (OI)

The OI tests were conducted in the same size of area as OF test used. On the first day, the mice were placed in the center of the open arena and freely explored the arena for five minutes for habituation. The following day, two identical objects were placed at equal distances to the walls and the mice were allowed to explore the objects freely for 10 minutes. The total interaction was acquired and analyzed by EthoVision XT 15.

#### Elevated plus maze (EPM)

The EPM consisted of two open arms and two closed arms having the same size 37 × 6 cm^2^ (15 cm walls for closed arms) and the maze was located at 40 cm height from the floor. The mice were placed in the 6 × 6 cm^2^ square center and were allowed to move freely on the maze for five minutes. The closed arms entries, time spent in closed arms, open arms entries, time spent in open arms and frequency of head dips were acquired and analyzed by EthoVision XT 15.

#### Modified Y-maze

The modified Y-maze consisted of three identical arms in “Y” shape and the size of each arm is 35 × 6 cm^2^ with 15 cm height walls. One of the arms was closed by a door in the training session and the mice were placed at one of the unclosed arms (**Figure 4e**). The mice were allowed to freely explore the unclosed two arms for 10 minutes. After one hour rest, the door was lifted to open the closed arm which is a “new arm” for the mice and the mice were placed at the same starting point as the training session. The chances to enter the “new arm” in the first turn were recorded.

#### Marble burying (MB)

The MB tests were performed in a ventilated cage GR900 having floor area of 904 cm^2^ size filled with approximately 5 cm deep of fresh wood chip bedding. The surface of the bedding was flattened, and 20 glass marbles (5 × 4) were placed evenly on the bedding. The mice were placed in the cage (one mouse per cage) and allowed to explore freely for 30 minutes. The number of buried marbles (2/3 or more covered by budding) was recorded. Between each test, the bedding was replaced with new one and the marbles and cages were cleaned with 70% ethanol.

#### Morris water maze (MWM)

The MWM tests were performed in a circular pool with 120 cm in diameter and four different cues (Ohara, Japan) were placed in four different directions: East (E), West (W), South (S) and North (N). The water was colored with non-toxic white dye and temperature was controlled at 23 ± 1 °C. The platform (10 cm in diameter) was submerged approximately 1 cm below the water surface. The procedure follows the previously published protocol [53]. In brief, the protocol consists of five consecutive days of training sessions with four trials per day and one probe test on the sixth day. The interval between trials was approximately 15 minutes. The platform was placed in the SW quadrant and the starting points for the mice follow the sequence described in previously published protocol [53]. The mice were allowed to swim for 60 seconds and if the mice did not reach the hidden platform, the mice were directed towards the platform by following the hand of the experimenter and then allowed to sit on the platform for 15 seconds. On day 6, the hidden platform was removed, and the mice were placed in NE and allowed to swim for 60 seconds for spatial memory recall. The track images, latency to escape, percentage of time in target quadrant, frequency to target quadrant, and velocity were acquired and analyzed by EthoVision XT 15.

### Electrophysiology

#### Drugs and Chemicals

All chemical compounds used in extracellular solutions were obtained from Sigma-Aldrich Sweden AB (Stockholm, Sweden). Kainic acid (KA) was obtained from Tocris Bioscience (Bristol, UK) and dissolved in Milli-Q water.

#### Hippocampal Slice Preparation

For obtaining hippocampal slices, the brain was extracted and placed in ice-cold artificial cerebrospinal fluid (ACSF) modified for dissection containing (in mM) 80 NaCl, 24 NaHCO_3_, 25 glucose, 1.25 NaH_2_PO_4_, 1 ascorbic acid, 3 Na pyruvate, 2.5 KCl, 4 MgCl_2_, 0.5 CaCl_2_, 75 sucrose, and bubbled with carbogen (95% O_2_ and 5% CO_2_). Horizontal sections (350 μm thick) of the ventral hippocampus of both hemispheres were cut with a Leica VT1200S vibratome (Leica Microsystems). After cutting, slices were transferred to a humidified interface holding chamber containing standard ACSF (in mM): 124 NaCl, 30 NaHCO_3_, 10 glucose, 1.25 NaH_2_PO_4_, 3.5 KCl, 1.5 MgCl_2_, 1.5 CaCl_2_, continuously supplied with humidified carbogen. The chamber was held at 37 °C in a water bath during slicing and subsequently allowed to cool down to room temperature for at least 60 min before any experimental manipulation.

#### Electrophysiology

Local field potential recordings (LFPs) were performed in a submerged recording chamber using glass microelectrodes (3–4 MΩ) filled with standard ACSF and placed in CA3 stratum pyramidal visualized using IR-DIC microscopy (Zeiss Axioskop, Germany and BX50WI Olympus, Japan).

Data were recorded with MultiClamp 700B and Axopatch 200B amplifiers (Molecular Devices), sampled at 10 kHz, conditioned using a HumBug 50 Hz noise eliminator, low pass filtered at 2 kHz, digitized (Digidata 1,440A, Molecular Devices, CA, USA) and stored on a hard disc using pCLAMP 10.4 software (Molecular Devices). Gamma oscillations were elicited by applying 100 nM KA to the extracellular bath and recorded at 34 °C. Oscillations were allowed to stabilize for at least 20 min before recording.

#### Data Analysis

Fast Fourier transformations for power spectra were calculated from 1 min long LFP data traces (segments of 8,192 points) using Clampfit 10.7 software (Molecular Devices). Gamma oscillation power was calculated as the integrated power spectrum between 20 and 80 Hz. Auto-correlograms were calculated in Clampfit using a 100 ms lag from the same LFP trace used for gamma power calculation. All LFP traces were pre-processed by applying a bandpass filter set to 15–40 Hz (RC-single pole) using Clampfit software.

Coefficient of rhythmicity (Cr) was calculated as a measure of the quality of gamma oscillations [54–56] and was defined as Cr = (α-β)/(α + β) with α corresponding to the value of the height of the second peak and β to the value of the depth of the first trough in the normalized auto-correlogram. Cr ranges from 0 to 1 with higher numbers denoting better rhythmicity in the analyzed activity. Only recordings having a Cr ≥ 0.01 were considered rhythmic. In all cases, the rhythm frequency predicted by the auto-correlogram was confirmed with the power spectrum of each recording segment analyzed.

## Statistical analysis

Data were analyzed by Student’s t-test for two-group comparisons, or by one-way or two-way ANOVA for three or more group comparisons when the data were normally distributed. If the data were not normally distributed, non-parametric tests were used. The detailed statistical analysis was stated in figure legends. All statistical analyses were performed using GraphPad Prism 8.

## Ethics approval and consent to participate

Ethical permissions for the mice used with ID 407 was obtained from Linköping ethical committee and ID 12570-2021 was obtained from Stockholm animal ethical board. Ethical permission for the mice study was obtained from RIKEN ethical committee. Care and use of mice were conducted in accordance with the EU Directive 2010/63/EU for animal experiments.

## Availability of data and materials

The data generated or analyzed during the current study are included in the paper and supplementary files.

## Declaration of Generative AI Use

The authors acknowledge the use of ChatGPT versions 4-6 (accessed 2024-2026) to edit passages of the manuscript and to reorganize text for clarity. All AI-assisted texts were reviewed, revised and approved by the authors, who take full responsibility for the accuracy and integrity of the work.

## Author contributions

RJ and PN initiated the project and designed the study. MH gave advice to the study design. TCS and TS provided *App* knock-in mice. Biochemical experiments were conducted by RJ, DDD, YG, MS. EV isolation and analysis were performed by LJ, VS, MH. Electrophysiology was conducted by AGI, FC, LEAG, HBT, AF. Mouse behavior tests were performed by ST, RJ. LMD were conducted by DD, HH. Label-free mass spectrometry was performed by AW, JB and the data were analyzed by RJ. The first draft of manuscript was written by RJ, LJ, VS, MH and PN.

## Acknowledgments

We thank the Animal Behavior Core facilty (ABCF) at Karolinska Institutet.

## List of abbreviations

Aβ: Amyloid β
AD: Alzheimer’s disease
APP: Amyloid precursor protein
Atg7: Autophagy-related gene 7
BL: Brain lysate
CA: Cornu ammonis
CaMKII: Calcium/calmodulin-dependent protein kinase II
cKO: conditional knockout
Cr: Coefficient of rhythmicity
EPM: Elevated plus maze
EV: Extracellular vesicle
FDR: False discovery rate
GO: Gene onthology
iAβ: intracellular Amyloid β
KCNAB2: Voltage-gated potassium channel subunit beta-2
LFP: Local field potential recordings
LFQ: Label free quantification
LMD: Laser microdissection
MB: Marble burying
MVB: Multivesicular bodies
MWM: Morris water maze
NTA: Nanoparticle tracking analysis
OF: Open field
OI: Object interaction
PKA: Protein Kinase A
PRKACA: Protein Kinase
cAMP-Activated Catalytic Subunit Alpha
PRKAR1A: cAMP-dependent protein kinase type I-alpha regulatory subunit
PS1: Presenelin-1
RIPK: Receptor-interacting protein kinases
WT: Wildtype

