## Supplemental Figures for "The degree of Amyloid β pathology determines the impact of autophagy deficiency"

^7^Theme Inflammation and Aging, Karolinska University Hospital, Huddinge, Sweden

^#^ Shared first author

*Corresponding author: Per Nilsson, email: Per.et.Nilsson@ki.se, Phone: +46705589143

**SUPPLEMENTARY MATERIAL**

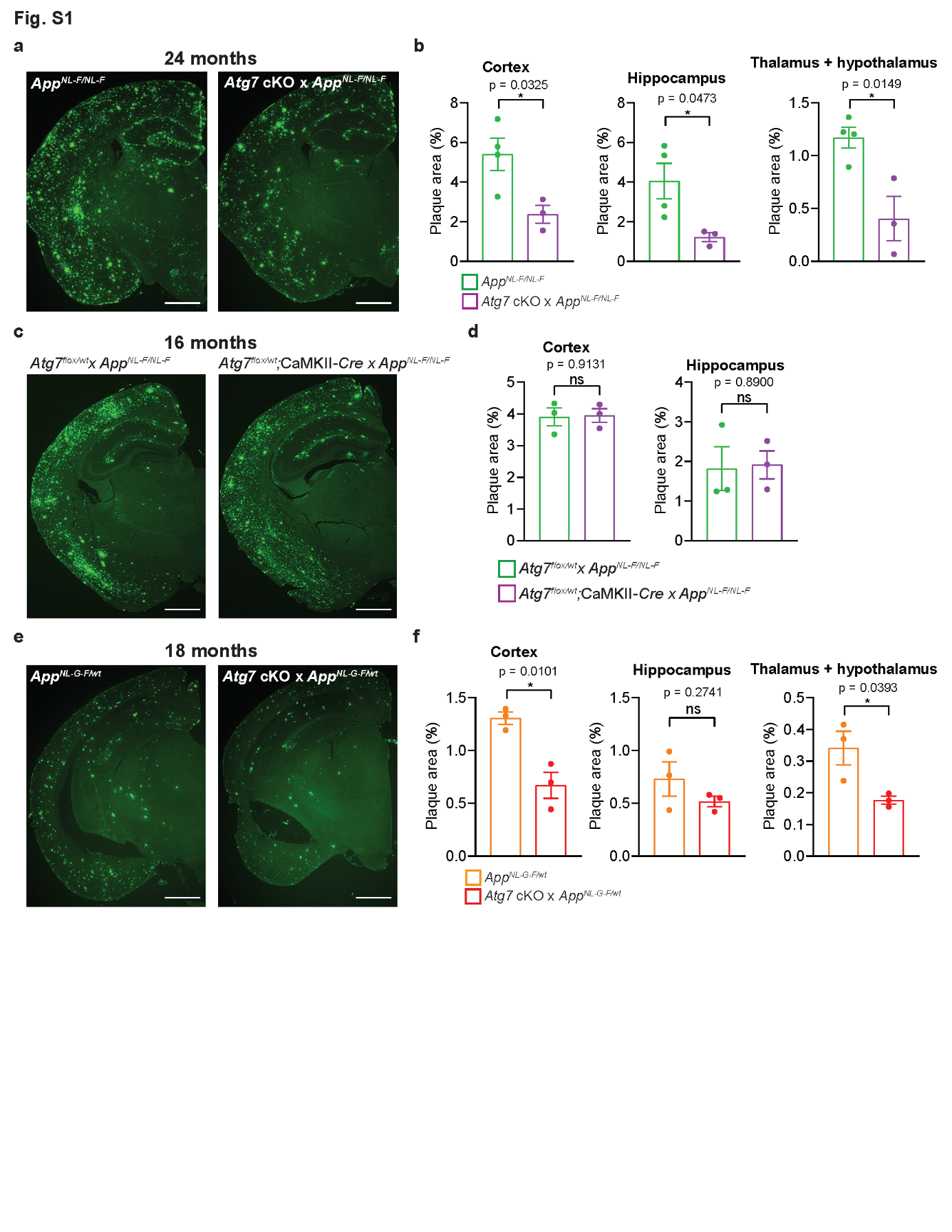

**Fig. S1. *Autophagy-deficiency decreased extracellular Aβ depositions in old App^NL-F/NL-F^ mice, but not in young App^NL-G-F/NL-G-F^ mice.***

(a) Immunohistochemistry of extracellular Aβ plaques in the brains of 24 months old *Atg7* cKO x *App^NL-F/NL-F^* and *App^NL-F/NL-F^* mice, and (b) quantification of the percentage of plaque areas in cortex, hippocampus, thalamus + hypothalamus and whole brain. (n = 3-4, **p* < 0.05). (c) Immunohistochemistry of extracellular Aβ plaques in the brains of 16 months old *Atg7^flox/wt^*; CaMKII*-Cre* x *App^NL-F/NL-F^* and *Atg7^flox/wt^* x *App^NL-F/NL-F^* mice, and (d) quantification of the percentage of plaque areas in cortex, hippocampus, and whole brain. (n = 3) (e) Immunohistochemistry of extracellular Aβ plaques in the brains of 18 months old *Atg7* cKO x *App^NL-G-F/wt^* and *App^NL-G-F/wt^* mice, and (f) quantification of the percentage of plaque areas in cortex, hippocampus, thalamus + hypothalamus and whole brain. (n = 3, **p* < 0.05). Scale bars, 1000 µm (a,c,e,g). Data in (b,d,f,h) were analyzed by two-tailed student’s t-test. Data are represented as mean ± SEM. ns: not significant.

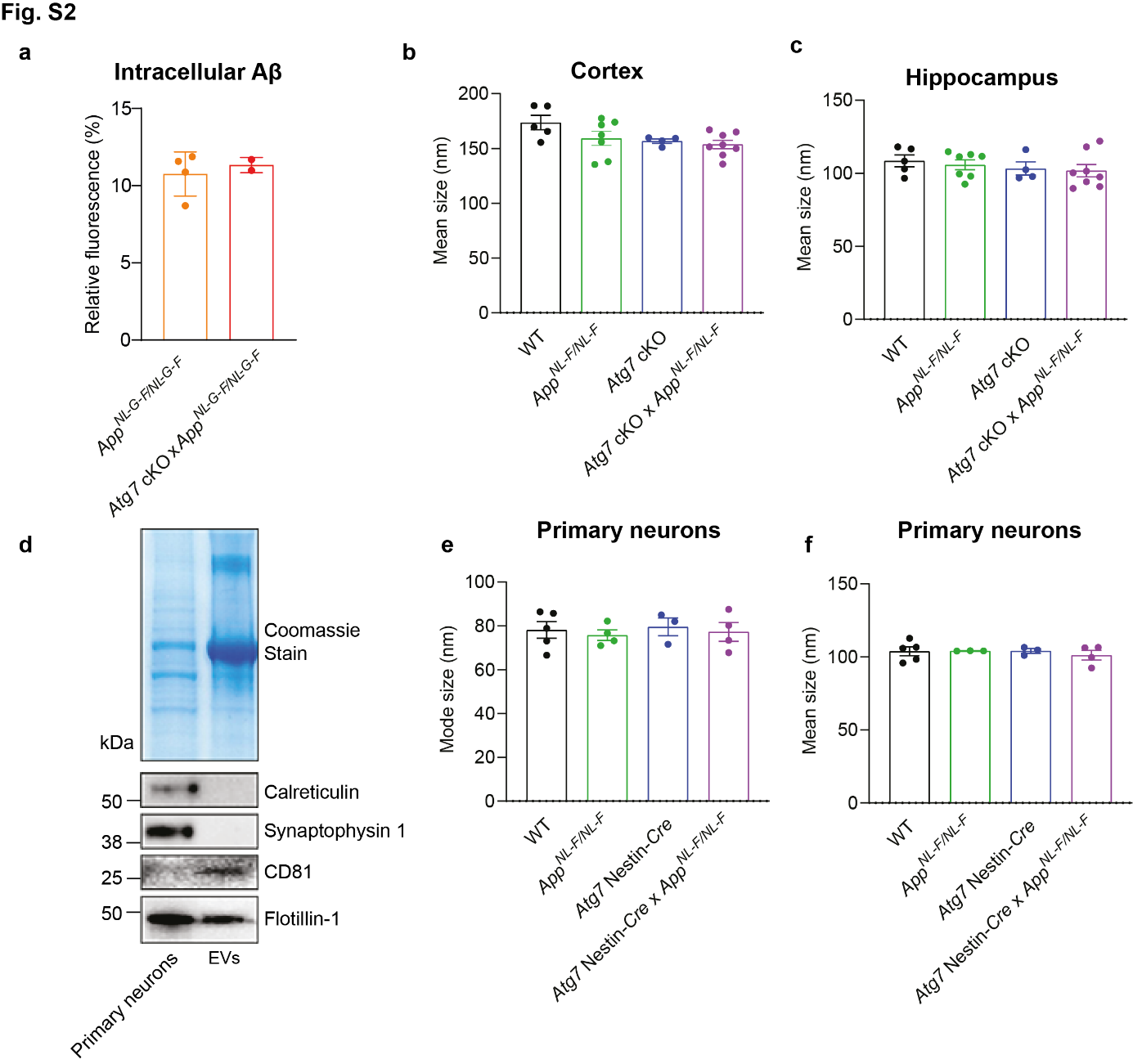

**Fig. S2. *Small EV isolation and characterization from mouse brain and conditioned medium of mouse primary neurons.***

(a) quantification of intracellular Aβ (iAβ) in hippocampus of 18-months-old *App^NL-G-F/NL-G-F^* (n=4) and *Atg7* cKO x *App^NL-G-F/NL-G-F^* mice (n=2). The quantification of EV mean size measured by NTA in cortex (b) and hippocampus (c) from 16 months old WT (n = 5), *App^NL-F/NL-F^* (n = 7), *Atg7* cKO (n = 4), and *Atg7* cKO x *App^NL-F/NL-F^* (n = 8) mice. (d) Immunoblots of primary neuron-derived EVs showing presence of EV markers CD81 and flotillin-1 and absence of the cellular markers calreticulin and synaptophysin 1, demonstrating no cellular or synapse vesicle contamination in the EV isolation. The amount of proteins loaded was visualized with Coomassie staining of the gel. Quantification of (e) the EV mode size and (f) mean size. The outliers were identified by Grubbs (Alpha = 0.05); Data in (b,c,e,f) were analyzed by one-way ANOVA followed by Tukey's multiple comparisons test; Data are represented as mean ± SEM. EVs: extracellular vesicles. Original blots shown in Supplementary files 2.

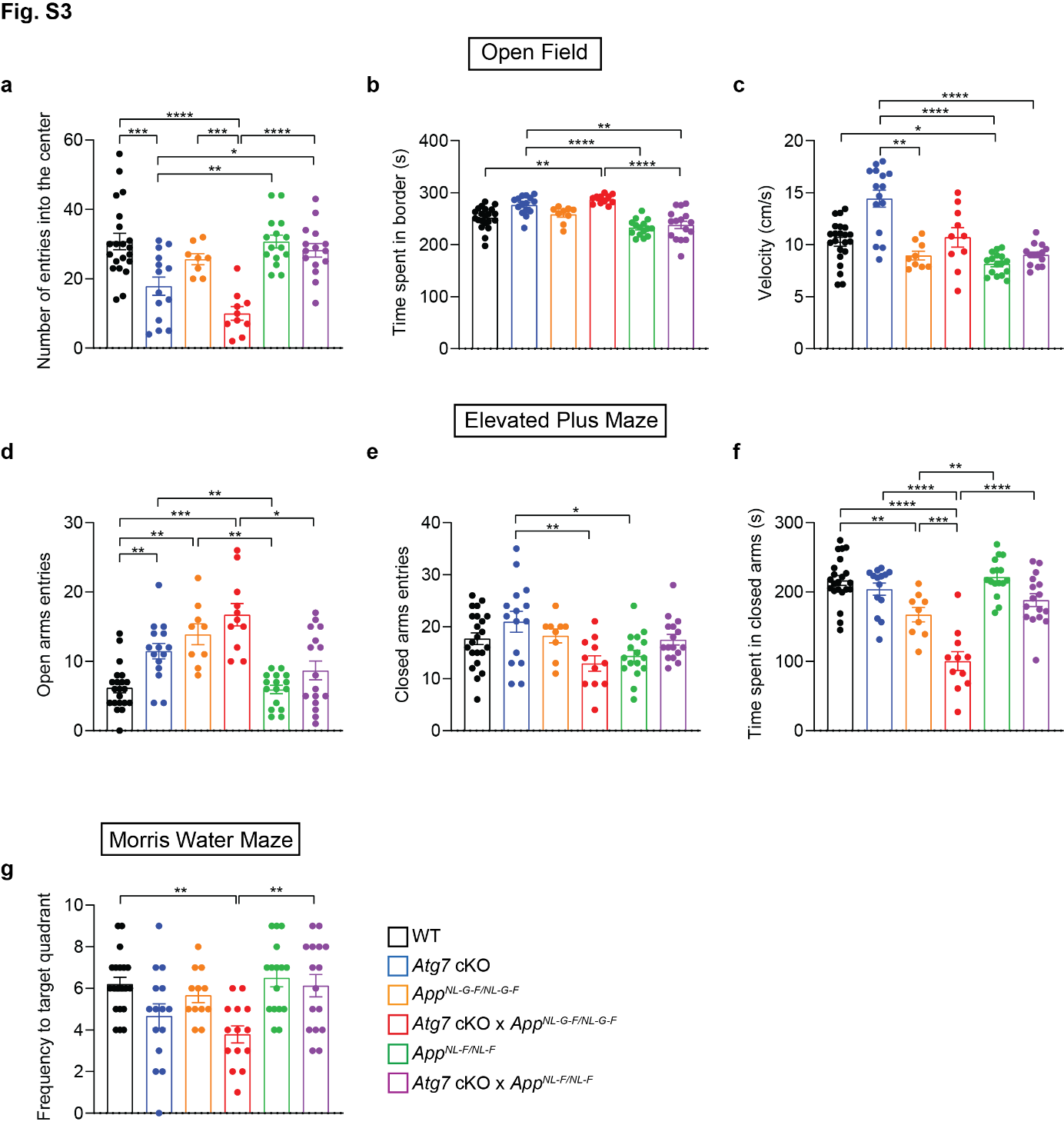

**Fig. S3. *Aβ amyloidosis ameliorates decreased ribosomal translation induced by lack of autophagy.***

(a) Quantification of number of entries into the center, (b) time spent in border and (c) velocity in OF test. Number of mice is the same as **Fig. 3b**. (**p* < 0.05, ***p* < 0.01, ****p* < 0.001, *****p* < 0.0001). (d) Quantification of open arms entries, (e) closed arms entries and (f) time spent in closed arms in EPM test. The number of mice is the same as **Fig. 3e**. (**p* < 0.05, ***p* < 0.01, ****p* < 0.001, *****p* < 0.0001). (g) Quantification of frequency to target quadrant in Day 6 probe test in MWM test. The number of mice is the same as **Fig. 4e**. (***p* < 0.01). Data in (d) were analyzed by Brown-Forsythe ANOVA test followed by Dunnett’s T3 multiple comparisons test; Data in (b,c) were analyzed by Kruskal-Wallis test followed by Dunn's multiple comparisons test; Data in (a,e,f,g) were analyzed by one-way ANOVA followed by Tukey's multiple comparisons test. Data are represented as mean ± SEM.

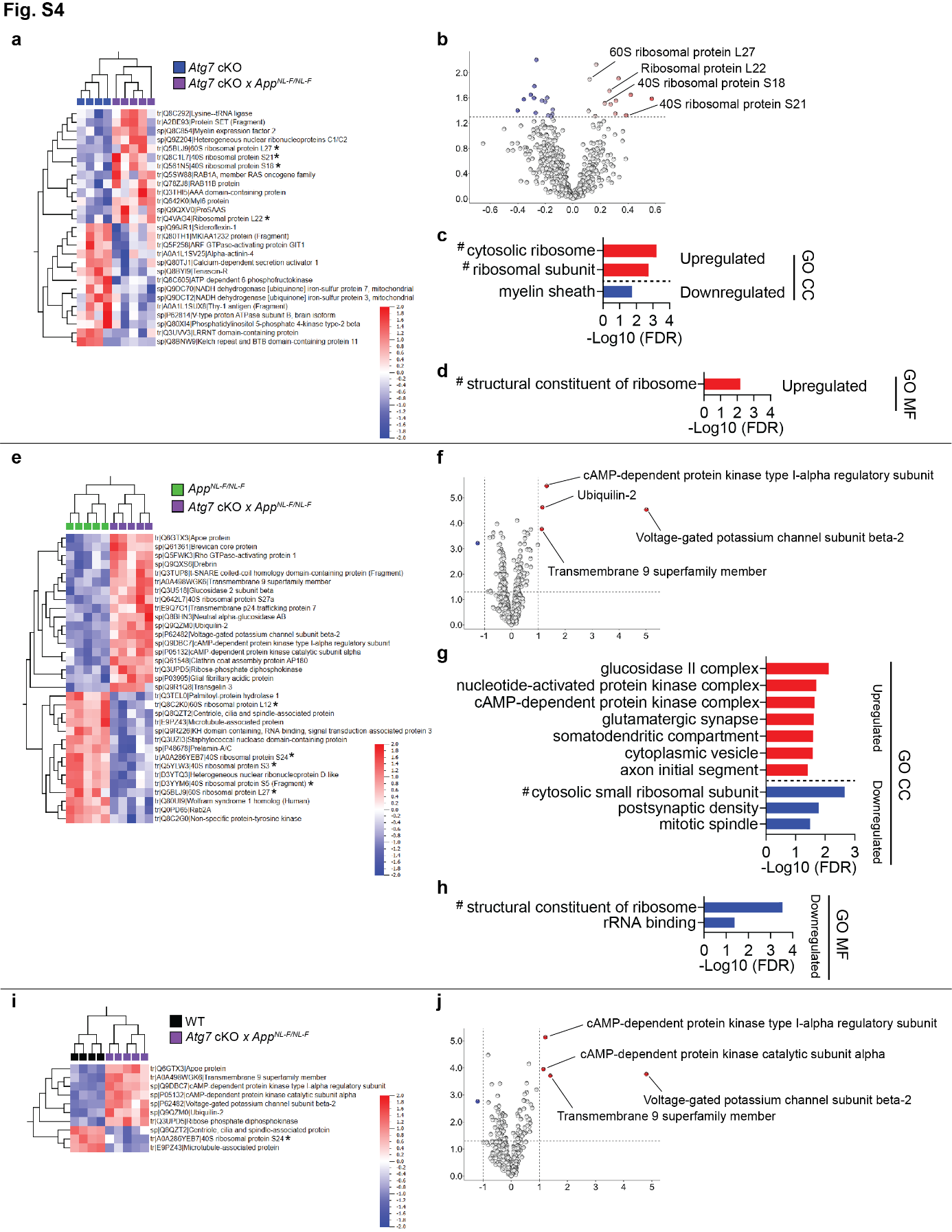

**Fig. S4. *Extended data for mouse behavior tests.***

(a) Heatmap of significantly (*p* < 0.05) altered proteins in *Atg7* cKO x *App^NL-F/NL-F^* mice as compared to *Atg7* cKO. (b) Volcano plot showing significantly upregulated ribosomal proteins. Dash line for Y-axis is *p* = 0.05. (c) GO CC and (d) GO MF using significantly altered proteins and the most specific subclasses were listed and sorted by FDR. FDR of CC/MF less than 0.05 were selected. (e) Heatmap of significantly (FDR < 0.05) altered proteins in *Atg7* cKO x *App^NL-F/NL-F^* mice as compared to *App^NL-F/NL-F^*. (f) Volcano plot showing significantly upregulated proteins with fold change > 2. Dash line for Y-axis is *p* = 0.05 and for X-axis is fold change = 2. (g) GO CC and (h) GO MF using significantly altered proteins and the most specific subclasses were listed and sorted by FDR. FDR of CC/MF less than 0.05 were selected. (i) Heatmap of significantly (FDR < 0.05) altered proteins in *Atg7* cKO x *App^NL-F/NL-F^* mice as compared to WT. (j) Volcano plot showing significantly upregulated proteins with fold change > 2. Dash line for Y-axis is *p* = 0.05 and for X-axis is fold change = 2. GO: gene ontology; CC: cellular component; MF: molecular function; # denotes ribosomal related GO CC or MF; * denotes ribosomal proteins.
